# Site-directed RNA editing of Na_V_1.7 alters ion selectivity and attenuates neuronal excitability

**DOI:** 10.64898/2026.12.15.774347

**Authors:** Juan Felipe Diaz Quiroz, Xiaoyang Cheng, Mark Estacion, Deborah Sipolski, Fadia Dib-Hajj, Sidharth Tyagi, Shujun Liu, Austin Li, Lakshmi Bangalore, Theodore Price, Greg Dussor, Eli Eisenberg, Stephen G. Waxman, Sulayman D. Dib-Hajj, Joshua J. C. Rosenthal

## Abstract

Using site-directed RNA editing (SDRE) of a sodium channel mRNA, we have developed a novel, generalizable approach to alter ion selectivity, effectively creating a counter-current electrical shunt that dampens neuronal excitability. For this proof-of-concept study, we chose to edit the human Na_V_1.7 channel, whose physiology and role in neuronal function have been widely studied. SDRE directs an engineered version of ADAR (Adenosine Deaminase that Acts on RNA) to a new target using a guide RNA (gRNA), where it precisely converts an adenosine to inosine, a translational mimic for guanosine. Editing the K1395 codon to R (AAG to AGG; K1395R) renders the Na_V_1.7 channel permeable to both Na^+^ and K^+^, but not Ca^2+^. Using an *in vitro* selection assay, we optimized gRNAs to selectively edit the second adenosine in this codon and then determined the efficacy and selectivity of our reagents by voltage-clamp and DNA sequencing in a hNa_V_1.7 HEK293 cell line. To enhance the translational potential of this approach, we tested our optimized reagents in human sensory neurons differentiated from induced pluripotent stem cells (iPSC-SNs). Voltage-clamp recordings and Sanger sequencing confirmed editing of endogenous Na_V_1.7 channels in iPSC-SNs. Current-clamp recordings demonstrated attenuated excitability, providing proof of principle that SDRE can selectively and efficiently alter the ion selectivity of a Na_V_ channel, thereby reducing neuronal excitability. This approach could have broad applications, as it can be adapted to target other ion channels that are involved in various excitability disorders.

## Introduction

Neuronal and muscle hyperexcitability underlies a broad range of human disorders, including epilepsy, pain, amyotrophic lateral sclerosis, and neuromyotonia ^1–3^. Although the factors that produce inappropriate firing vary, from receptor hypersensitivity to diminished inhibition, they produce a common outcome: an elevated frequency of action potentials within the circuit. Because of this, voltage-gated sodium (Na_V_) channels are a common target for therapeutic modulation, most often via small molecule inhibitors ^4–8^. The development of safe and effective small molecule blockers has been challenging for a variety of reasons. Human genomes encode 9 different Na_V_ channels, and their pore regions, where many blockers interact, are highly conserved _9,10_. Subtype-specific blockers of Nav channels, when administered systemically, can have on-target effects in unintended cells which impose a limitation for clinical use ^4,11^. These issues underscore the importance of exploring new approaches for modulating Na_V_ function. A general shift in paradigm would be to redesign the channels themselves through genetic or epigenetic manipulation, rather than blocking them. Thus, instead of eliminating channel activity, one could adjust their functional properties, allowing for more nuanced circuit manipulations.

Selectivity for Na^+^ over other cations is a critical property of Na_V_ channels underlying their essential role in firing action potentials ^12,13^. Sequence analysis and site-directed mutagenesis studies identified four invariant amino acids as the major determinants of Na^+^ ion selectivity within the selectivity filter of Na_V_ channels: Asp (D), Glu (E), Lys (K) and Ala (A), which together form the DEKA motif ^14^. Each amino acid within DEKA resides at an equivalent position in the pore-forming transmembrane segments from each of the four homologous domains of eukaryotic Na_V_ channels **(Fig. 1A)**. Early studies showed that the K/R substitution in this motif in Na_V_1.4 (DE**K**A →DE**R**A; K1395 in Na_V_1.7) made the channel permeable to both Na^+^ and K^+^ (P_K_/P_Na_=0.9, compared to WT P_K_/P_Na_=0.03) ^15,16^ and increased the resistance to tetrodotoxin (TTX) by ∼26-fold _17_. It makes intuitive sense that if neurons were to express a DERA variant, the enhanced K^+^ permeability would create an electric shunt during an action potential that would dampen excitability.

**Figure 1.**
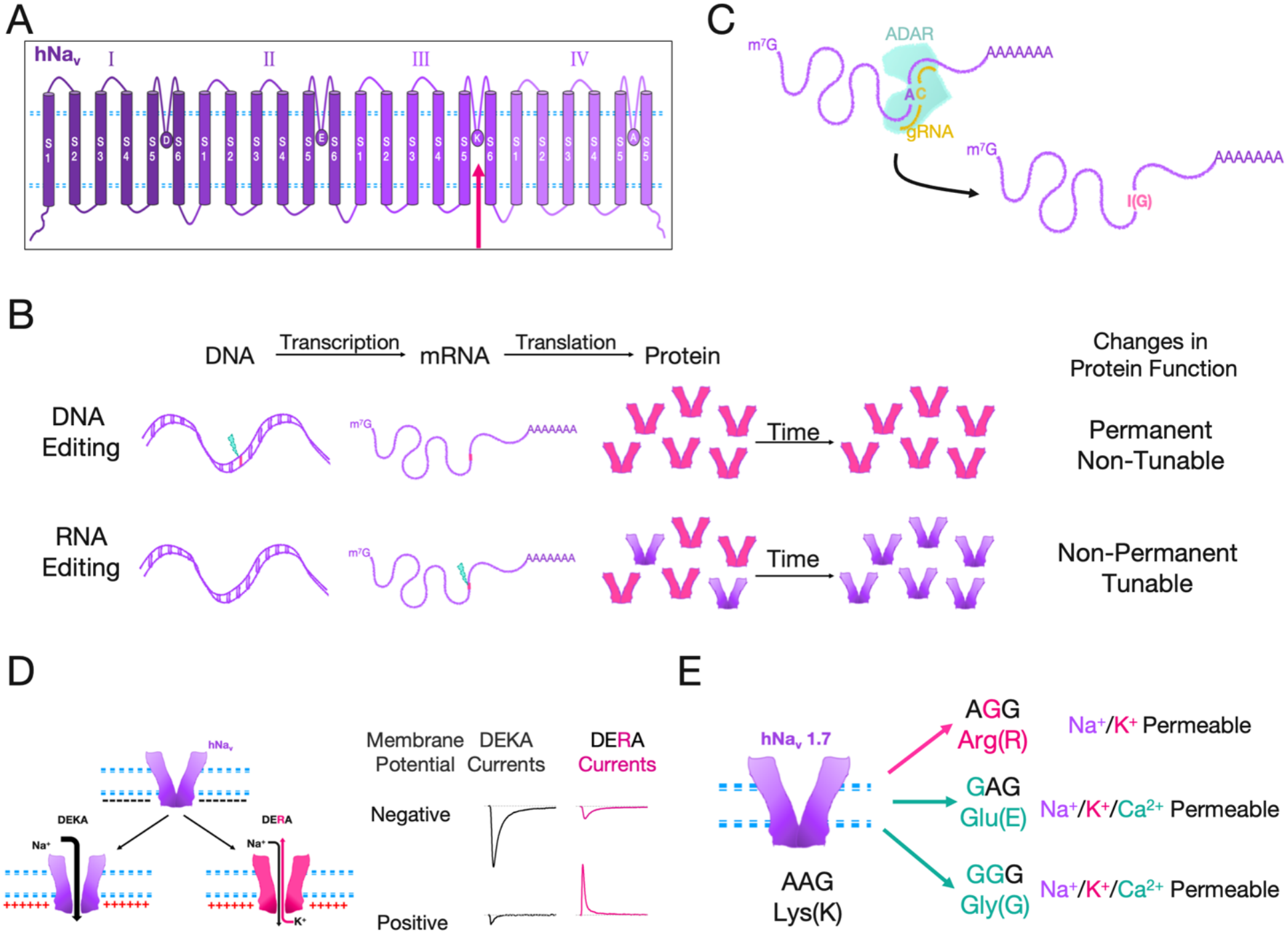
Site-Directed RNA Editing as a strategy for tunable modulation of Nav1.7 and neuronal excitability. **A)** Voltage gated sodium channels have stereotypical structures. Navs are composed by four domains (I-IV) with each containing six transmembrane segments (S1-S6). Specific residues (Asp (D), Glu (E), Lys (K) and Ala (A)) in the pore forming loops between S5 and S6 in each domain form the DEKA motif that determines ion selectivity, especially K in domain III (red arrow). **B)** Protein function can be modified by editing (cyan lightning) DNA or RNA. Changes at the DNA level will lead to the expression of only the edited protein (magenta) while changes at the RNA level will lead to the expression of a mixture of edited and unedited (purple) protein. Overtime, expression of the edited protein would fade if the RNA altered, while if the DNA is altered, the expression of the edited protein will be permanent. **C)** In Side-Directed RNA editing a target Adeosine (A) in the coding region of mRNA (purple) can be edited by ADAR by using a guide RNA (gRNA with a C mismatch opposite to the target A) that recruits ADAR and provides the double stranded RNA substrate needed. ADAR will change the target A into an Inosine (magenta I) that will be read as a Guanosine (G) by the translation machinery. **D)** Voltage gated sodium channels will open in response membrane potential depolarization. As the channel opens, extracellular Na^+^ will flow into the cell. Nav channels with a DERA motif are permeable to both Na^+^ and K^+^. As the DERA channel opens, extracellular Na^+^ will enter the cell as intracellular K^+^ will flow out the cells. Idealized current traces show that at negative membrane potentials DEKA channels would show bigger inward currents in comparison to DERA channels; and at positive membrane potential DEKA channels would show small inward currents while DERA channels would show big outward currents. **E)** DEKA’s lysine codon in in human Nav1.7 is AAG. Editing the second A in the codon would change the K into R, making the channel permeable to Na+ and K+. However, editing the first or both A’s in the codon, would change the K into E or G rendering the channel permeable to Na^+^, K^+^ and Ca^2+^.

In principle, the introduction of a K→R mutation within DEKA could be used as a therapeutic approach to suppress neuronal excitability. CRISPR-mediated base-editing might be an obvious strategy to create these changes. However, DNA-level manipulations would be permanent, a non-desirable outcome for most applications. Changes in mRNA, on the other hand, would be transient and tunable, producing a more appropriate outcome for non-congenital conditions **(Fig. 1B)**. In animals, RNA editing is a natural process used to introduce point mutations to fine-tune protein function ^18^. The most common mechanism is the conversion of adenosine (A) to inosine (I), catalyzed by adenosine deaminases acting on RNA (ADAR) enzymes **(Fig. 1C)**. Because inosine is recognized as guanosine (G) during translation, editing can cause amino acid recoding and the modification of protein function ^19–21^. Several important natural targets for mammalian ADARs are messages encoding ion channels and receptors ^22^, underscoring the potential utility of redirecting the natural process of RNA editing through site-directed RNA editing (SDRE) for therapeutic applications in excitability disorders ^23,24^.

Broadly, two main strategies for SDRE have emerged. The first involves the delivery of antisense guide RNAs (gRNAs) to recruit endogenous ADAR to a previously unedited site. Because ADARs require double-stranded RNA (dsRNA) structures for binding and editing, the gRNA serves the dual function of targeting and substrate formation^23,25^. For the second, both an antisense gRNA and the catalytic domain of ADAR that has been engineered to bind to the gRNA are delivered ^24^. By relying on a single component, the first strategy has the advantage of simplicity; however, it is dependent on the local expression of ADAR, which is not uniform across organs and tissues^26^. In addition, neighboring residues greatly impact the ability of ADAR to edit a specific adenosine, so editing efficiency varies between targets when recruiting endogenous ADAR ^23^. For the second strategy, not only is the enzymatic activity supplied to the tissue, but ADAR’s catalytic domain can be engineered to edit adenosines in unfavorable neighboring contexts. To date, most applications of either SDRE strategy have focused on the reversion of G→A nonsense and missense mutations ^24^. Little attention has been paid to the re-engineering of physiological function ^25,27^.

We reasoned that SDRE could be deployed to enhance the K^+^ permeability of a Na_V_ channel, temporally overlapping and countering the sodium conductance during an action potential; this carefully focused change would be expected to clamp down the excitability of neurons. To recode DEKA to DERA in Na_V_ channels, the second adenosine of the lysine codon (A**<u>A</u>**A or A**<u>A</u>**G) must be converted to inosine, rendering the channel permeable to monovalent cations. For this approach to work, a technical challenge would need to be overcome: Editing of the first, or first and second adenosines would recode to glutamate (E) or glycine (G), respectively. The K→E was shown to render the Nav1.4 channel permeable to divalent cations as well, which is an undesirable outcome enabling inappropriate Ca^2+^ entry ^15,28^; the K→G substitution has not been previously tested for the effect on Nav ion selectivity. In this study we proposed that specifically editing K to R in the DEKA motif via SDRE could be used as a general platform for controlling excitability. We hypothesized that this modification would greatly reduce the driving force for sodium currents at negative membrane potentials and generate a counter-current that opposes excitability at positive potentials **(Fig. 1D)**.

As proof of principle, we chose to target the K1395 codon of human Na_V_1.7 (hNa_V_1.7, **Fig. 1E)**, a channel preferentially expressed in nociceptors and other sensory and autonomic neurons ^9,29,30^ whose physiology and role in electrogenesis are especially well understood ^31–33^. Current therapeutic approaches to modulate Na_V_1.7 channel activity have focused largely on small-molecule blockers and have not yielded clinically meaningful results ^3,34^. The SDRE approach presents an attractive alternative with isoform specificity that relies on the Watson-Crick base pairing of gRNAs, if specific gRNAs can be identified via selection protocols ^24^. Importantly, SDRE has the potential for relatively long duration effects (*i.e.*, the turnover time of edited Na_V_ mRNAs and proteins compared to the pharmacokinetics of small molecules). By leveraging RNA editing to redesign the machinery underlying neurophysiological processes, we aim to establish a new paradigm for modulating excitability for therapeutic applications.

## Results

### K1395 substitutions in hNa_V_1.7 alter ion selectivity and gating properties of the channel

Editing of hNa_V_1.7 K1395 codon (AAG) presents a challenge for ADAR editing because it contains two consecutive adenosines, only the second of which is the target to produce the K1395R conversion (AGG; **Fig. 1E).** Based on experiments using other Na_V_ channels ^15,16^, this change would be expected to render the channel selectively permeable to Na^+^ and K⁺. Modification of the first A, however (GAG), would recode a K→E, resulting in Na_V_ channels that are predicted to conduct Ca²⁺ as well ^28^; modification of both A’s (GGG) would recode a K→G, which has not been previously studied for its effects on ion selectivity.

To determine how on- and off-target editing at the AAG codon would affect Na_V_1.7 channel properties, plasmid expression constructs that express hNa_V_1.7 WT, K1395E, K1395G, and K1395R were produced by site-directed mutagenesis and transiently transfected into HEK-293 cells. Whole-cell recordings were performed 24-48 hours after transfection. In NaCl-containing bath solutions, all four channels produced voltage-dependent sodium currents (**Fig. 2 and Sup. Fig. 1**). Currents from K1395 mutant channels exhibit features distinct from those of WT channels, characterized by relatively small inward currents and large outward currents **(Fig. 2A, Sup. Fig. 1A, Table 1)**. Voltage-dependence of activation for K1395R and K1395G channels displayed a small depolarized shift, while that of K1395E was similar to that of the WT channel **(Sup. Fig. 2A-B, Table 1)**. Statistical analysis of steady-state fast inactivation revealed a small but significant difference in V_1/2,fast_ between K1395E and K1395G channels (**Sup. Fig. 2A-B, Table 1**). K1395 substitutions also conferred TTX resistance to mutant channels (**Sup. Fig. 3**), consistent with other studies ^17,35^.

**Figure 2.**
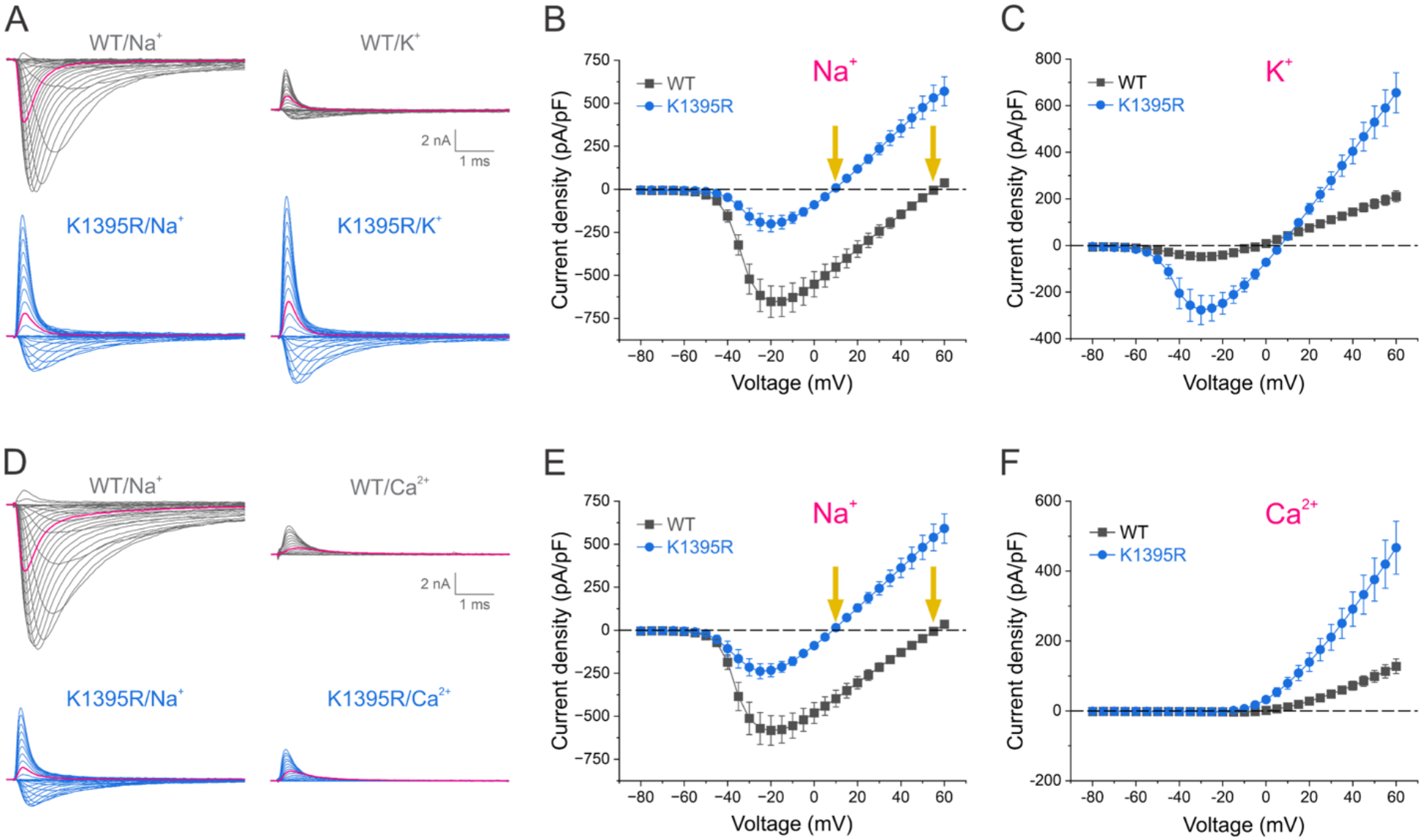
The biophysical properties of hNa_V_1.7 WT and K1395R channels expressed in HEK 293 cells. **A)** Representative traces from cells expressing WT (grey) or K1395R (blue) channels in NaCl-bath and corresponding recordings in KCl-bath from the same cell, with currents evoked by stimuli at +20 mV being highlighted (Pink traces). The same scale bar is applied for all four recordings. The amplitude of inward currents produced by K1395R channel in KCl-bath is similar to that in NaCl-bath, suggesting equal permeability of K1395R channel to K^+^ and Na^+^, which is different compared to Na_V_1.7 WT channels. **B** and **C)** The current density-voltage relationships of WT and K1395R channels in NaCl-bath **(B)** and KCl-bath **(C)**. A reference line (dashed black line) at 0 mV was added to delineate the reversal potential (V_rev_). In NaCl-bath **(B)**, the V_rev_ of K1395R was significantly shifted in a hyperpolarized direction (highlighted by golden arrows), which led to smaller current density, when compared to that of WT channel. In KCl-bath **(C)**, K1395R produced large inward currents, suggesting increased K^+^ permeability, and a slightly depolarized V_rev_ when compare with that of WT channel. **D)** Representative traces from cells expressing WT (grey) or K1395R (blue) channels in NaCl-bath and corresponding recordings in CaCl_2_-bath from the same cell, with currents evoked by stimuli at +20 mV being highlighted (pink traces). The same scale bar is applied for all four recordings. **E** and **F)** The current density-voltage relationships of WT and K1395R channels in NaCl-bath **(E)** and CaCl_2_-bath **(F)**. A reference line (dashed black line) at 0 mV was added to delineate the reversal potential (V_rev_). In NaCl-bath **(E)**, the V_rev_ of K1395R was significantly shifted in a hyperpolarized direction (highlighted by golden arrows), consistent with results shown in B. In CaCl_2_-bath **(F)**, neither WT nor K1395R channels produced inward currents, indicating that both channels are impermeable to Ca^2+^. Data were presented as mean ± SE.

**Table 1.** The biophysical properties of Nav1.7 WT and K1395 mutant channels expressed in HEK 293 cells with NaCl-based external solution and KF-based pipette solution.

|  | **I<sub>density</sub>** |  | **V<sub>rev</sub>** |  | **Activation** |  |  |  | **Steady-state fast inactivation** |  |  |
|  | **(pA/pF)** | **n** | **(mV)** | **n** | **G<sub>max</sub>** | **V<sub>1/2,act</sub>** | ***k*** | **n** | **V<sub>1/2,fast</sub>** | ***k*** | **n** |
|---|---|---|---|---|---|---|---|---|---|---|---|
| **WT** | 633 ± 56 | 34 | 54.0 ± 0.8 | 35 | 0.120 ± 0.011 | -31.0 ± 0.9 | 5.84 ± 0.29 | 23 | -82.6 ± 1.2 | 7.48 ± 0.44 | 19 |
| **K1395R** | 257 ± 39* | 32 | 9.3 ± 0.3* | 32 | 0.206 ± 0.019* | -25.8 ± 1.1* | 7.61 ± 0.26* | 32 | -82.1 ± 1.1 | 7.16 ± 0.29 | 25 |
| **K1395E** | 75 ± 9*<sup>#</sup> | 33 | 16.2 ± 0.6*<sup>#</sup> | 26 | 0.051 ± 0.006*<sup>#</sup> | -29.0 ± 0.9 | 6.86 ± 0.21* | 24 | -86.1 ± 1.4 | 6.35 ± 0.28 | 19 |
| **K1395G** | 122 ± 17*<sup>#</sup> | 29 | 10.6 ± 0.5*<sup>†</sup> | 23 | 0.107 ± 0.014<sup>#</sup> | -25.7 ± 1.2* | 6.94 ± 0.26* | 23 | -79.4 ± 1.1<sup>†</sup> | 6.51 ± 0.31 | 18 |

\* *p* < 0.05 vs WT, # *p* < 0.05 K1395E and K1395G vs K1395R, † *p* < 0.05 K1395G vs K1395E, One-way ANOVA followed by Tukey test except for current density, which was compared using Kruskal-Wallis ANOVA followed by *Dunn’s* test.

### Validating the effect of the K1395 substitution on K^+^ selectivity in Na_V_1.7

The reversal potentials (V_rev_) of all three mutant channels in NaCl bath were significantly shifted in a hyperpolarized direction (K1395R: 9.3 ± 0.3 mV; K1395E: 16.2 ± 0.6 mV; and K1395G: 10.6 ± 0.5 mV) **(Fig. 2, Sup. Fig. 1B, Table 1)**, when compared to the WT channel (54.0 ± 0.8 mV), indicating changes in ion selectivity. Consistent with hyperpolarized V_rev_, which reduces the driving force of inward currents, average current densities of the K1395 mutants were smaller than that of WT channel, in the order of K1395R > K1395G ≥ K1395E **(Fig. 2B, Sup. Fig. 1B, Table 1)**.

Shifts in V_rev_ of mutant channels confirmed the critical role of Nav1.7 K1395 in cation selectivity. To determine their relative K^+^ permeability, extracellular Na^+^ was replaced with K^+^, making it the dominant cation inside and out. Currents were recorded with the same I-V protocol as above. The opening of Na_V_1.7 channels leads to the influx of extracellular K^+^ at potentials more negative than V_rev_ and the efflux of both K^+^ and Na^+^ at potentials more positive. Currents from mutant and WT channels differ significantly in amplitude despite having similar shapes **(Fig. 2A, Sup. Fig. 1A)**. The low K^+^ permeability of WT led to small inward currents (52 ± 8 pA/pF, **Table 2**) and a low *I_K_/I_Na_* ratio (0.07 ± 0.01, **Fig. 2A**, **Table 2)**; in contrast, all three mutant channels generated large inward K^+^ currents (I_K_) and their *I_K_/I_Na_* ratio were over 20-fold greater than that of the WT channel **(Table 2)**. In fact, all three mutant channels exhibited essentially equal permeability for Na^+^ and K^+^ **(Table 2).** Due to the low K^+^ permeability of WT, replacing extracellular Na^+^ with K^+^ caused a dramatic shift in V_rev_ for WT channels (53.9 ± 1.4 mV in Na^+^ vs -5.6 ± 1.0 mV in K^+^), but not for mutant channels **(Fig. 2B, C**, **Sup. Fig. 1B, C, Table 2).**

**Table 2.** The K^+^ permeability of Nav1.7 WT and K1395 mutants expressed in HEK 293 cells (with KF-based pipette solution).

|  | **V<sub>rev</sub> (mV)** |  | ***P<sub>K</sub>/P<sub>Na</sub>*** | ***I<sub>K</sub>/I<sub>Na</sub>*** | ***I<sub>K</sub>* density (pA/pF)** | **n** | **Activation** |  |  |
|  | In NaCl-Bath | In KCl-Bath |  |  |  |  | **V<sub>1/2,act</sub>** | ***k*** | **n** |
|---|---|---|---|---|---|---|---|---|---|
| **WT** | 53.9 ± 1.4 | -5.6 ± 1.0 | 0.11 ± 0.01 | 0.07 ± 0.01 | 52 ± 9 | 11 | -34.3 ± 1.5 | 7.85 ± 0.71 | 11 |
| **K1395R** | 9.3 ± 0.3* | 6.9 ± 0.4* | 1.09 ± 0.02* | 1.44 ± 0.06* | 293 ± 61* | 15 | -34.8 ± 2.0 | 7.10 ± 0.47 | 15 |
| **K1395E** | 16.9 ± 1.2*<sup>#</sup> | 13.8 ± 0.8*<sup>#</sup> | 1.07 ± 0.04* | 1.72 ± 0.14*<sup>#</sup> | 155 ± 28 | 9 | -40.7 ± 1.7 | 6.15 ± 0.37 | 9 |
| **K1395G** | 11.5 ± 1.2*<sup>†</sup> | 9.6 ± 1.0*<sup>†</sup> | 1.11 ± 0.03* | 1.68 ± 0.09* | 254 ± 51* | 8 | -40.2 ± 2.7 | 5.75 ± 0.43 | 8 |

\* *p* < 0.05 vs WT; # *p* < 0.05 K1395E and K1395G vs K1395R; † *p* < 0.05 K1395G vs K1395E, One-way ANOVA followed by Tukey test except for current density, which was compared using Kruskal-Wallis ANOVA followed by *Dunn’s* test.

### Effect of the K1395 substitution on Ca^2+^ permeability of Nav1.7 channel

Favre et al. showed that the K1237R mutation in rat Na_V_1.4 (the equivalent position to K1395R in human Na_v_1.7) did not increase Ca^2+^ permeability, while substitution by other residues rendered the channel permeable to Ca^2+^, although E or G were not tested specifically^15^. Heinemann *et al.* ^28^ tested the effect of K1422E in rat Na_V_1.2 and showed that it rendered the channel permeable to Ca^2+^. No previous study tested the effect of substitution of lysine by glycine at this position in Na_V_ channels. To determine the Ca^2+^ permeability of hNa_V_1.7 K1395R/E/G mutant channels, extracellular Na^+^ was replaced with Ca^2+^, and currents were recorded using a similar I-V protocol as above (**Fig. 2D and Sup. Fig. 1D).** While no apparent inward currents were observed in cells expressing WT and K1395R channels, both K1395E and K1395G produced relatively large inward currents (**Fig. 2F and Sup. Fig. 1F**). Only outward currents were recorded in cells expressing WT or K1395R channels, indicating that neither is permeable to Ca^2+^. K1395E and K1395G showed similar inward Ca^2+^ current density, with V_rev_ of K1395E (62.8 ± 1.0 mV, **Table 3**) being more depolarized, compared to that of K1395G (43.5 ± 0.9 mV, **Sup. Fig. 1F, Table 3**). The relative Ca^2+^ permeability (P_Ca_/P_Na_) of K1395E is significantly higher than that of K1395G, suggesting a higher Ca^2+^ permeability (K1395E: 1.84 ± 0.09, p < 0.05 vs K1395G: 1.13 ± 0.05, **Table 3)**.

**Table 3.** The Ca^2+^ permeability of Nav1.7 WT and K1395 mutants expressed in HEK 293 cells (using KF-based pipette solution).

|  | **V<sub>rev</sub> (mV)** |  | ***P<sub>Ca</sub>/P<sub>Na</sub>*** | ***I<sub>Ca</sub>/I<sub>Na</sub>*** | ***I<sub>Ca</sub>* density (pA/pF)** | **n** | **Activation** |  |  |
|  | In NaCl-Bath | In CaCl<sub>2</sub>-Bath |  |  |  |  | **V<sub>1/2,act</sub>** | ***k*** | **n** |
|---|---|---|---|---|---|---|---|---|---|
| **WT** | 53.8 ± 1.1 | -2.2 ± 1.3 | NA | NA | NA | 11 | NA | NA |  |
| **K1395R** | 9.5 ± 0.5* | -14.8 ± 1.6* | NA | NA | NA | 8 | NA | NA |  |
| **K1395E** | 17.8 ± 1.1*<sup>#</sup> | 62.8 ± 1.0*<sup>#</sup> | 1.84 ± 0.09 | 2.26 ± 0.10 | 127 ± 20 | 8 | -2.1 ± 1.9 | 5.96 ± 0.24 | 8 |
| **K1395G** | 10.4 ± 0.6*<sup>†</sup> | 43.5 ± 0.9*<sup>#†</sup> | 1.13 ± 0.05<sup>†</sup> | 1.12 ± 0.12<sup>†</sup> | 130 ± 20 | 11 | 4.1 ± 2.2 | 7.96 ± 0.56<sup>†</sup> | 10 |

\* *p* < 0.05 vs WT; # *p* < 0.05 K1395E and K1395G vs K1395R; † *p* < 0.05 K1395G vs K1395E, One-way ANOVA followed by Tukey test or two sample *t* test.

### Effect of the K1395R substitution on biophysical properties of Nav1.7 in DRG neurons

To assess the effects of K1395R substitution on the properties of Na_V_1.7 in native DRG neurons, where the channel can form more native-like channel complexes, and to assess our ability to detect the presence of the K1395R currents in the presence of endogenous WT channels, we expressed both WT and K1395R channels in adult rat DRG neurons (GFP-P2A was fused to the N-terminus of constructs to identify transfected cells) ^36^. Voltage-clamp recordings of total voltage-dependent Na^+^ currents **(Sup. Fig. 4A)** show that neurons expressing K1395R channels exhibited a robust shift in V_rev_, despite the presence of endogenous sodium channels **(Sup Fig. 4B and Fig. 2**). The V_rev_ of WT channels in external Na^+^ was similar to that observed in HEK 293 cells **(Sup. Table 1)**. For K1395R, 9 cells show V_rev_ more hyperpolarized than the other 4 neurons in external Na^+^ (K1395R: 13.1± 0.9 mV vs K1395R-low: 28.0 ± 3.0 mV, **Sup. Table 1**), probably due to different expression levels of the transfected channels. The hyperpolarized reversal potential of K1395R channels means smaller driving force for Na^+^ influx, and as expected, the current density of WT channel in external Na^+^ is significantly larger than that of K1395R channel (WT: 999 ± 201 pA/pF; K1395R: 395 ± 57 pA/pF, p < 0.05, **Sup. Table 1)**.

For the representative recordings of K1395R in external Na^+^, the trace at +20 mV (highlighted with pink color) shows a fast-activating outward current followed by an inward current (**Sup. Fig. 4A**). This fast outward current is generated by the opening of K1395R channels, and the inward current is from endogenous WT sodium channels. After switching to external K^+^, the inward currents at +20 mV disappeared because the endogenous sodium channels have exceedingly low K^+^ permeability.

The I-V curves of WT and K1395R channels in DRG neurons were similar to those in HEK-293 cells **(Sup. Fig. 4B)**. Despite the presence of endogenous sodium channels, the activation curve of neurons expressing K1395R channels is more depolarized compared to that of neurons expressing WT channels, and a similar shift in half-voltage of activation (V_1/2,act_) was observed in DRG neurons expressing K1395R compared to neurons expressing WT channel (**Sup. Fig. 4C, Sup. Table 1**). This is probably caused by the high level of K1395R channel expression within transfected neurons. The demonstration that high K1395R expression is sufficient to shift V_rev_ of total sodium currents in DRG neurons permits us to examine the effect of K1395R expression on neuronal excitability.

### Expression of K1395R attenuates excitability of DRG neurons treated with inflammatory mediators

For a proof-of-concept that K1395R edited channels would reduce the excitability of DRG neurons, we transfected WT or K1395R channels into adult rat DRG neurons and studied neuronal firing under current-clamp. Because small DRG neurons that are transfected with WT Na_V_1.7 generally fire at low frequency ^37,38^, it is hard to evaluate the effect of K1395R channel which we hypothesize would further reduce firing frequencies; thus we mimicked pathological conditions that induce DRG neuron hyperexcitability by treating the cells with a cocktail of inflammatory mediators (IM) that are known to increase Na_V_1.7 current density ^39^ and excitability ^40,41^.

Pretreatment with the IM cocktail increased evoked excitability of DRG neurons. We observed comparable spontaneous firing of action potentials (APs) in neurons expressing WT channels (5/25 cells) or K1395R channels (4/30 cells). For non-spontaneously firing neurons, voltage-clamp recordings were performed after current-clamp recordings to examine the expression of endogenous Na_V_1.8 channels in all cells as well as K1395R channels in neurons transfected with K1395R construct. We excluded cells in both groups from further analysis if they had < 1nA Nav1.8 current, and excluded cells from the K1395R group if they showed no K1395R properties (outward current at 40mV below 5 nA). In total, 19 neurons expressing WT and 18 neurons expressing K1395R were analyzed. There was no significant difference in resting membrane potential between these groups (WT: -60.4 ± 2.0 mV; K1295R: -60.0 ± 1.3 mV; **Sup. Fig. 4D**). K1395R expression significantly increased the current threshold required to produce an action potential (WT: 133 ± 25 pA; K1395R: 252 ± 35 pA, p < 0.05; **Sup. Fig. 4E, Sup. Table 2**). To see whether the peak AP amplitude is affected, APs were also evoked by a series of brief (2-ms) current injections. While there is no statistically significant difference in current threshold (p > 0.05), the AP peak amplitude was significantly reduced in cells expressing K1395R channels (WT: 58.0 ± 2.4 mV; K1395R: 33.5 ± 4.0 mV, p < 0.05; **Sup. Table 2**). Because DRG neurons express multiple Na_V_ subtypes, the AP peak is determined by the weighted contributions from all of their reversal potentials. The reduced AP peak in neurons expressing K1395R is consistent with its hyperpolarized reversal potential observed in voltage-clamp recordings.

We then examined the effect of K1395R on repetitive firing by evoking trains of APs with a series of 500-ms step current injections in 25-pA increments. Representative traces of APs evoked by 100- and 300-pA injections expressing WT or K1395R channels show marked reduction in responses for neurons expressing K1395R vs WT channels **(Sup. Fig. 4F)**. For the population of DRG neurons that were recorded, the average area under the curve (AUC) is 1324 ± 350 for WT and 330 ± 50 for K1395R (p < 0.05), confirming the concept that expression of K1395R edited channels would reduce excitability of DRG neurons **(Sup. Fig 4G)**.

### Development of gRNAs for specific and efficient editing of hNa_v_1.7 K1395R

Editing the K1395 codon of hNav1.7 (AAG) presents a challenge because it contains two consecutive adenosines, only the second of which is the desired target **(Fig. 1E)**. At the outset of this project, it was expected that existing SDRE systems might not adequately distinguish between the two A’s in this codon. We elected to use the λN-BoxB SDRE system ^42,43^ because of its versatility across cell types and the fact that it uses genetically encoded gRNAs which can be improved by selection. The system has two components: an engineered editing enzyme and a guide RNA (gRNA) (**Fig. 3A**). The editing enzyme is comprised of four repeats of the λ bacteriophage N peptide fused to the deaminase domain of human wild-type ADAR2 (referred to as 4λNDD hereinafter) ^43^. The gRNA is an 84 nt RNA oligonucleotide, with a 29 nt central region fully complementary to the target mRNA except for a C mismatch opposite the target A to enhance editing efficiency ^44^. Flanking the central region are boxB RNA hairpins (BoxBs) that bind the λN peptide. Outside of the BoxBs, are 10 nt anchor regions complementary to the target mRNA, providing additional stability. For initial testing in HEK-293T cells constitutively expressing hNav1.7, the gRNAs, driven by human U6 promoter, and the editing enzyme, driven by a CMV promoter, were delivered on separate plasmids by lipid-based transfection. Although this system effectively promotes RNA editing both *in vitro* and *in vivo* on codons with single A’s ^42,43,45,46^, as expected, initial experiments showed that it did not distinguish between the two A’s in codon K1395; both were edited at ∼30% efficiency (**Fig. 3B**). This data underscored the need to improve the specificity of editing in our system.

**Figure 3.**
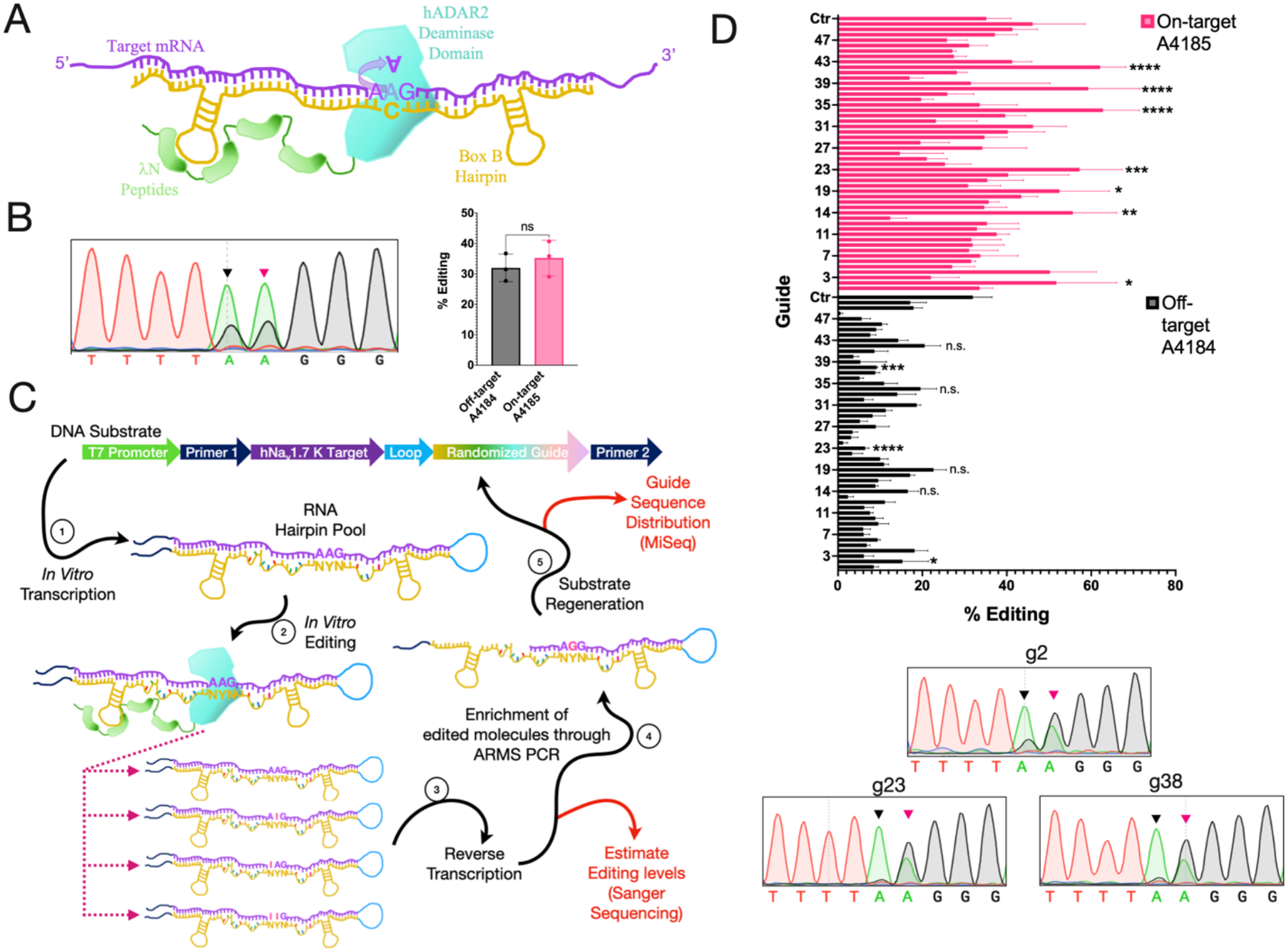
In vitro selection strategy identifies guide RNAs that promote efficient and specific editing of Nav1.7. **A)** In the SDRE system used, the deaminase domain of human ADAR2 (teal) is fused to four repeats of the lambda(λ)N peptide (green). The fusion enzyme is directed to the target mRNA (purple) by a guide RNA (gold) that has two BoxB hairpins that bind to the λN peptides. The gRNA has a C mismatch opposite to the target A that facilitates the base flipping mechanism of ADAR, improving editing efficiency. **B)** Representative chromatogram and bar graph showing that the target A4185 (magenta arrowhead) and the off-target A4184 (black arrowhead) in Nav1.7 are edited at similar levels when using a fully complementary gRNA (Unpaired t test, ns, not significant, n=3). **C)** Schematic of the selection assay used. A DNA substrate composed of a T7 promoter (green), 2 universal primers (Primer 1and Primer 2 in blue), a 55nt long hNav 1.7 target region (purple) a loop region (light blue) and the randomized guides was transcribed in vitro **(1)** to generate a pool of RNA hairpins. The pool was then edited **(2)** by incubation with a cellular extract from HEK293 cells overexpressing the recombinant 4λNDD-WT and the edited pool was reverse transcribed **(3)** into cDNA. PCR amplicons were sequenced by Sanger to estimate overall editing levels. From the cDNA pool, edited molecules were enriched via ARMS PCR **(4)** and used as template to regenerate the DNA substrate **(5).** The regenerated substrates were sent for NGS to determine changes guide sequence distribution. **D)** Editing percentages in HEK-293T cells expressing hNAv 1.7 of the top 50 most enriched guides in the selection assay. Seven guides showed significantly higher on-target A4185 editing in comparison to the fully complementary control. Out of those 7, only 3 (g2, g23 and g38) also showed significantly lower off-target A4184 editing (2 way ANOVA, Šídák’s multiple comparisons test, n=3 independent cultures, *p < 0.05, **p < 0.01, ***p < 0.001, ****p < 0.0001; n.s., not significant). Representative chromatograms for these guides show the increase in on-target editing (magenta arrowheads) and the reduction in off-target editing (black arrowheads).

Naturally occurring ADAR substrates are typically imperfect duplexes which contain mismatches and bulges ^47–49^. Accordingly, we hypothesized that a revised gRNA design could achieve more specific and efficient editing in our system. *A priori*, it is difficult to predict where to place mismatches in a gRNA to improve editing specificity. Instead, we selected improved gRNAs from a randomized pool by adapting an *in vitro* screening and selection assay that we previously developed ^50^. The assay was based on the ability of randomized gRNAs to drive editing of a small RNA target which consisted of a region surrounding the Nav1.7 K1395 codon **(Fig. 3C-1)**. To be able to identify gRNAs that produced editing using DNA sequencing, the gRNA and the target were linked into a single molecule with a small connector loop. In the DNA template for these molecules, the gRNA region between the BoxB loops was randomized such that each position contained the complementary base 91% of the time, and a mismatched base 9% of the time (3% for each non-complementary base). The pool of DNA templates was then converted into RNA substrates by *in vitro* transcription. The selection process involved incubating the RNA substrate pool with a cellular extract from HEK-293T cells overexpressing the recombinant 4λNDD-WT **(Fig. 3C-2)** so that competent gRNAs would drive editing. Afterwards, the pool was made into cDNA **(Fig. 3C-3)** and was used to generate an amplicon where overall editing efficiency across the pool could be monitored by Sanger sequencing. Also, from the cDNA pool, sequences edited at the second A in codon K1395 were selected from unedited and mis-edited sequences (those edited at the first A) via ARMS PCR ^51^ **(Fig. 3C-4)**. For the selected molecules, the full DNA substrate, including the target region and the gRNA sequences that promoted successful outcomes, was regenerated **(Fig. 3C-5)**. Using this template, a new round of the selection was then initiated. Over nine rounds of selection, editing efficiency at the targeted A increased from ∼30% to ∼40%, indicating an enrichment for more efficient guides **(Sup. Fig. 5A)**. Editing at the first A in the codon (off-target) decreased from ∼35% to ∼10%, indicating that the assay also enriched for more selective guides.

**Figure 4.**
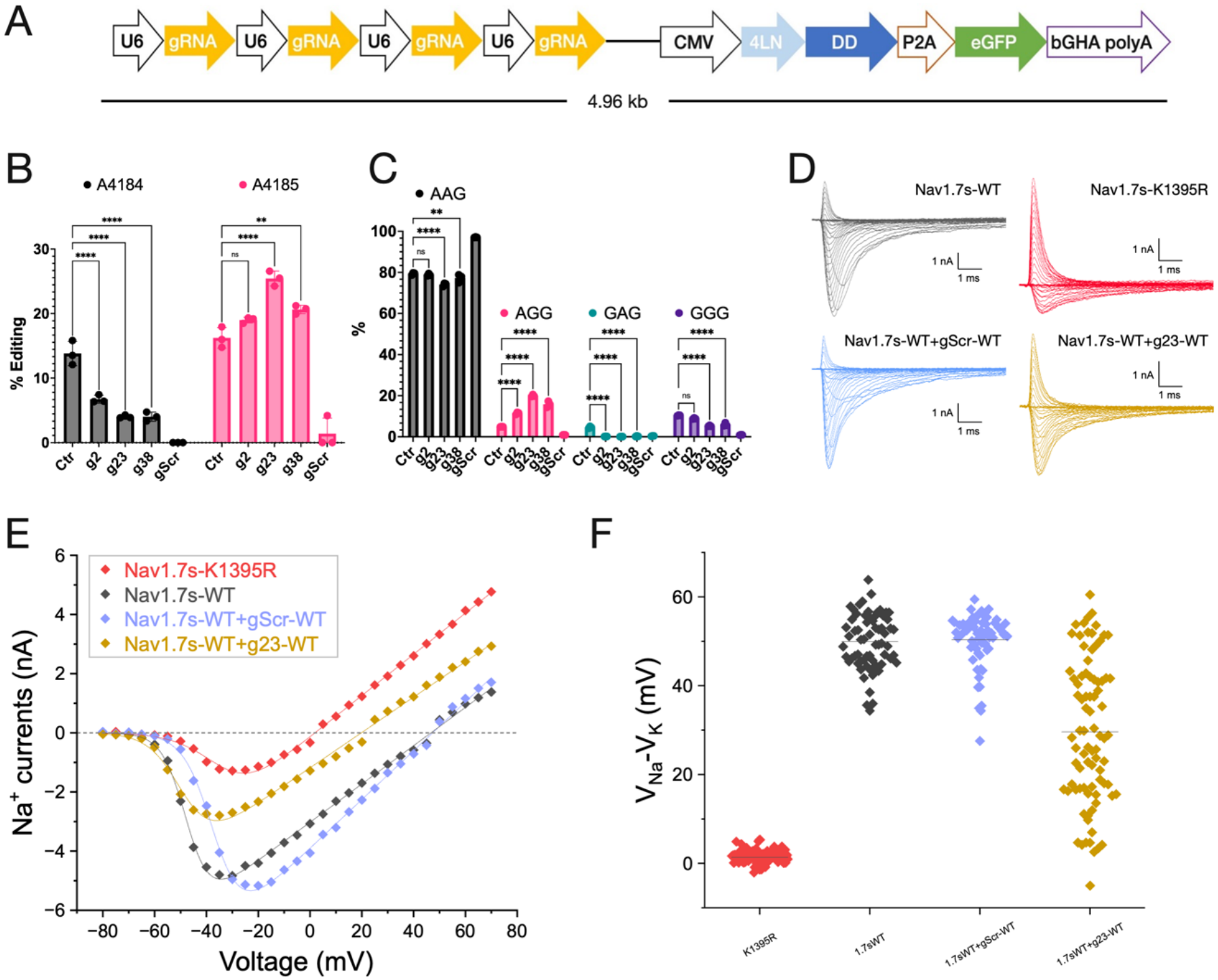
SDRE modifies hNav 1.7 properties in HEK293 cells. **A)** Map of the expression cassette used for single plasmid transfections. Four repeats of the gRNA under a U6 promoter are upstream the 4λNDD under a CMV promoter. The editing enzyme is fused to eGFP through a self-cleaving P2A peptide. **B)** NGS analysis shows that all three selected guides significantly reduced off-target editing of A4184 in comparison to a fully complementary control gRNA. Only g23 and g38 showed significantly higher editing of on-target A4185 in comparison to a fully complementary control gRNA. (2 way ANOVA, n=3 independent cultures, *p < 0.05, **p < 0.01, ***p < 0.001, ****p < 0.0001; n.s., not significant). **C)** NGS analysis showing the codon prevalence after editing. Both g23 and g38 significantly increased prevalence of AGG while significantly reducing the prevalence of AAG, GAG and GGG codons in comparison to a fully complementary control gRNA. (2 way ANOVA, n=3 independent cultures, *p < 0.05, **p < 0.01, ***p < 0.001, ****p < 0.0001; n.s., not significant). **D-F)** Functional evaluation of editing efficacy of SDRE reagents using voltage-clamp recordings. Sus h1.7s-WT cells were transfected by inactive (gScr-4λNDD-WT) or active (g23-4λNDD-WT) SDRE and cells with GFP signal were sorted for high intensity green fluorescence and loaded on Qchips and voltage-clamp recordings were done using the Qube 384 automated patch-clamp system. **D)** Representative currents of Sus h1.7s-WT (grey), Sus h1.7s-K1395R (red), and Sus h1.7s-WT transfected with gScr-4λNDD-WT (light blue) or g23-4λNDD-WT (golden) editing reagent recorded in NaCl-bath. **E)** Current-voltage relationship of recordings presented in **C**. A reference line (dashed gray line) at 0 mV was added to delineate the reversal potential (V_rev_) for each cell. Sus h1.7s-WT transfected with gScr-4λNDD-WT (light blue) shows similar V_rev_ as untransfected Sus h1.7s-WT cell, while V_rev_ of Sus h1.7s-WT transfected with active SDRE g23-4λNDD-WT (golden) falls between WT and K1395R channels, suggesting the expression of edited channels. **F)** Shift of ΔV_rev_ from 3 independent runs. A large spread of ΔV_rev_ values was observed in Sus hNav1.7s cells transfected with the active SDRE, but not Sus h1.7s-WT transfected with inactive SDRE, or the untransfected control cell lines. The g23-4λNDD-WT can edit human hNav1.7s channels with a calculated efficiency of 29%. Data were presented as mean ± SE.

**Figure 5.**
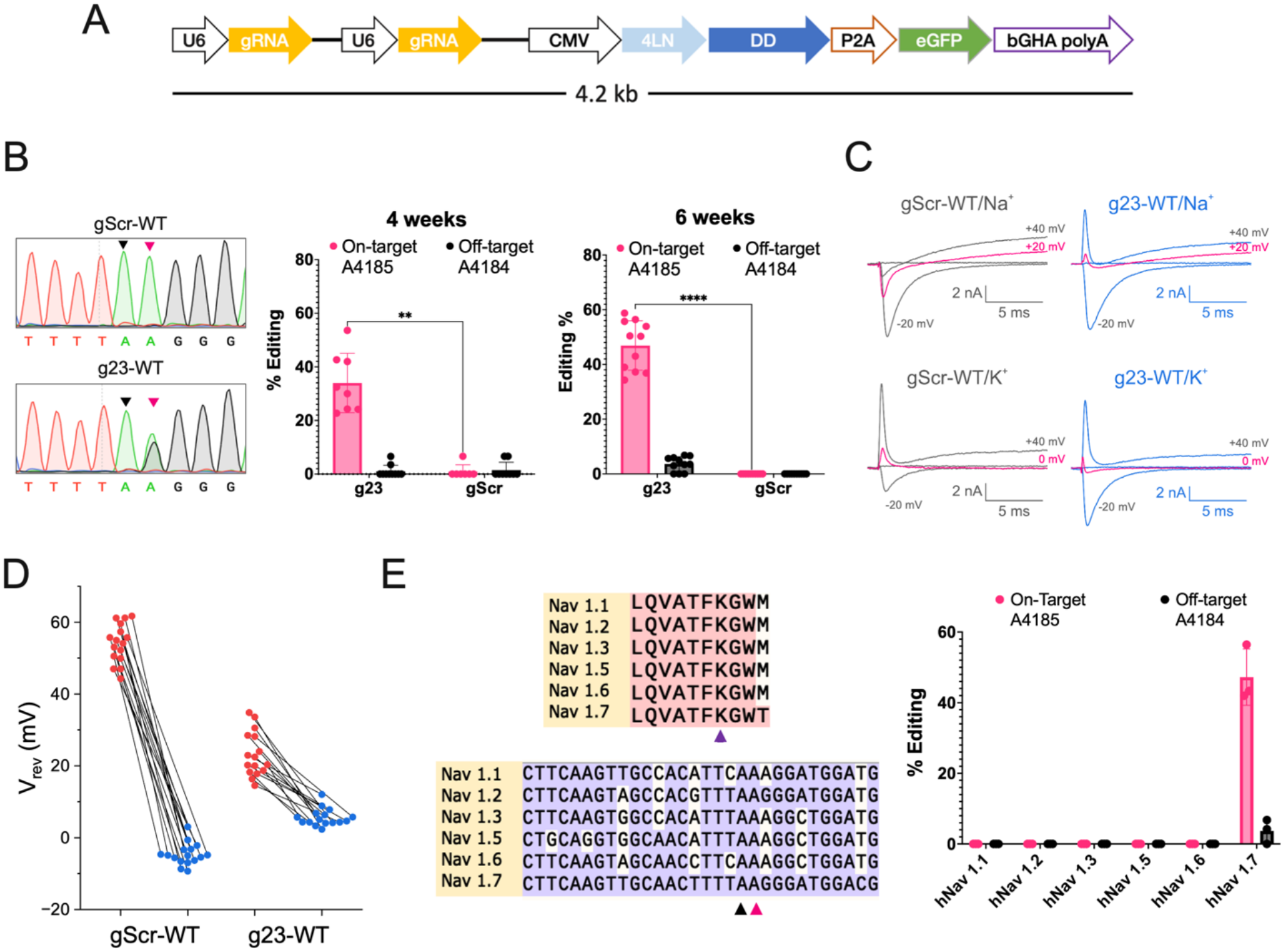
Active SDRE reagent AAV9.g23-4λNDD-WT can edit endogenous Nav1.7 channels in human iPSC-SNs. **A)** Map of the expression cassette used for AAV9 transduction. Two repeats of the gRNA under a U6 promoter are upstream the 4λNDD under a CMV promoter. The editing enzyme is fused to eGFP through a self-cleaving P2A peptide. **B)** Representative chromatogram and bar graph showing that the target A4185 (magenta arrowhead) but not the off-target A4184 (black arrowhead) in Nav1.7 is edited in human iPSC-SNs when using active g23-4λNDD-WT (n= 8 for 4 weeks, n=11 for 6 weeks) but not inactive gScr-4λNDD-WT reagents (2 way ANOVA, n= 7 for 4 weeks, n=10 for 6 weeks, **p < 0.01, ****p < 0.0001). **C)** Representative recordings from two iPSC-SNs infected with inactive gScr-4λNDD-WT (left panels) or (right panels) SDRE reagents. For clarity, only traces at selected potentials (-80, -20, -20, and -40 mV for recordings in NaCl-bath; -80, -20, 0, and +40 for recordings in KCl-bath) are shown. Currents evoked by +20 mV (in NaCl-bath) and 0 mV (in KCl-bath) are highlighted in pink, which reveal a hyperpolarized V_rev_ in NaCl-bath (top panels) and a slightly depolarized V_rev_ in KCl-bath (bottom panels) by g23-4λNDD-WT expression. **D)** The shifts of V_rev_ (ΔV_rev_) in iPSC-SNs infected with gScr-4λNDD-WT (left panels) or g23-4λNDD-WT (right panels) when external NaCl-bath was replaced with KCl-bath. Cells infected with active g23-4λNDD-WT exhibit reduced ΔV_rev_ when compared with cells infected with inactive gScr-4λNDD-WT, indicating expression of edited endogenous Nav1.7 channels. **E)** Amino acid and nucleotide alignments of the target region of Nav 1.7 with other Navs expressed in iPSC-SNs showing the target K1395 (purple arrowhead), A4185 (magenta arrowhead) and off-target A4184 (black arrowhead). Bar graph shows that editing is only detected in Nav 1.7 but not in the other Navs expressed in iPSC-SNs (n=3).

To track gRNA enrichment during the selection assay, we performed low-coverage next generation sequencing (NGS; MiSeq) on regenerated substrates after each round. As an internal control, the starting pool of substrates were evenly divided between T and C at the position complimentary to the target A. Based on ADAR’s preferences, a C mismatch should improve editing and predictably, a C was selected by the assay **(Sup. Fig. 5B)**. Complementarity was enriched at positions surrounding the target (-1, 1, 2, and 3), highlighting the importance of a stable structure in this region. Conversely, positions -2 and 18 exhibited a preference for a non-complementary base, and positions 4, 5, 6 and 16 showed no strong base preference. Interestingly, a G opposite the off-target A was not selected, despite the fact that G mismatches are known to inhibit editing ^52^. The NGS data also provided a ranked list of the most frequent gRNA sequences that were enriched during the selection process **(Sup. Fig. 5C)**.

Although the selection assay was designed to identify superior gRNA sequences, there was no guarantee that the selected molecules would perform better. This is because the selection assay relied on *in vitro* reactions with substrates where the target, a partial hNa_V_1.7 sequence, and the gRNA were fused in the same molecule. Our intention, however, was to deliver the gRNA into cells *in trans*. To test the ability of selected gRNAs to edit hNa_V_1.7 K1395 in cells, the 50 most abundant sequences were cloned into separate expression plasmids driven by the U6 promoter. These plasmids were co-transfected into HEK-293T cells constitutively expressing hNa_V_1.7 with a separate plasmid containing CMV-driven 4λNDD fused in-frame with an eGFP linked via a self-cleaving P2A peptide. This design allowed eGFP to serve as a proxy for 4λNDD expression and fluorescence-based sorting of transfected cells. On-target and off-target editing efficiencies, evaluated by RT-PCR followed by Sanger Sequencing, varied considerably between the gRNAs (**Fig. 3D**). On-target editing ranged between 12-62%, and 7 gRNAs produced statistically superior editing than a perfectly duplexed control with a C mismatch opposite the target A. Out of these 7 gRNAs, only three (g2, g23, and g38) also led to significantly reduced off-target editing at the first A in the K1395 codon. These results confirm the effectiveness of the screening assay in generating gRNAs tailored for challenging editing contexts where both efficacy and selectivity need to be considered.

### Site-Directed RNA editing of K1395 changes ion selectivity of hNa_v_1.7 channel

An advantage of the 4λNDD-BoxB system is that both the gRNA and the enzyme can be genetically encoded, enabling the simultaneous delivery of both in a single vector. Accordingly, we constructed a single vector containing four repeats of the gRNA, each under the control of the U6 promoter, and the 4λNDD -P2A-eGFP under the control of a CMV promoter (**Fig. 4A**).

To assess whether the simultaneous delivery of gRNA and enzyme on a single plasmid produced efficient and specific editing, we transfected HEK-293T cells constitutively expressing hNa_V_1.7 with single vectors encoding 4λNDD and gRNAs 2, 23 or 38. Two control gRNAs were also used: one, a perfectly duplexed sequence with a C/A mismatch, and another with a scrambled sequence. Four days post-transfection, cells were selected based on eGFP fluorescence, and editing was determined by RT-PCR and Sanger sequencing. While the overall editing efficiency decreased compared to the delivery of two plasmids (**Fig. 3D**), g23 and g38 exhibited significantly higher on-target editing compared to the perfectly duplexed control gRNA (**Fig. 4B**). The three selected guides also showed significantly lower off-target editing at the first A relative to the perfectly duplexed control. As anticipated, the scrambled guide did not induce editing. To investigate the specific codon changes induced by each guide, hNa_V_1.7 target amplicons were sequenced using MiSeq so that on-target and off-target combinations could be assessed in individual molecules. Results revealed that all three guides significantly increased the presence of the Arg (AGG) codon in comparison to the control. However, only g23 and g38 significantly reduced the frequencies of the AAG (Lys), GAG (Glu), and GGG (Gly) codons relative to the control guide (**Fig. 4C**). Further functional analysis focused on g23 as it achieved marginally better editing than g38 (**Fig. 4B**).

### Evaluating efficacy of SDRE reagents based upon change in Na^+^/K^+^ selectivity

While experiments to this point quantified editing at the mRNA-level, functional studies are essential for evaluating editing efficiency of our reagents on the channel proteins inserted in the plasma membrane. Our data has confirmed that WT Na_V_1.7 channels are barely permeable to K^+^ (*P_K_/P_Na_* = 0.11 ± 0.01, **Table 2**) but become equally permeable to Na^+^ and K^+^ with the K1395R substitution (*P_K_/P_Na_* = 1.09 ± 0.02, **Table 2**). According to the extended Goldman-Hodgkin-Katz equation ^53^, this change in K^+^ permeability will alter the reversal potential (V_rev_), and the bigger the shift in V_rev_, the higher the percentage of edited channels in that cell; therefore, we can evaluate protein-level editing efficacy of SDRE reagents based on the shift in V_rev_ measured in cells under voltage-clamp (See Supplemental Materials for description of the method).

Assuming K1395R is the dominant isoform of edited channels, a functional assay was established to evaluate editing efficacy of SDRE reagents using a high throughput (384 well) automated patch clamp system. HEK-293 cells stably expressing hNa_V_1.7s or hNa_V_1.7s-K1395R were adapted to grow in suspension cultures, named as Sus h1.7s-WT and Sus h1.7s-K1395R. Four groups of cells are required for evaluating the editing efficacy of SDRE reagents: 1) Sus h1.7s-WT cells transfected with a scrambled gRNA (gScr) and 4λNDD-P2A-GFP, 2) Sus h1.7s-WT cells transfected with g23 and 4λNDD-P2A-GFP, 3) untransfected Sus h1.7s-WT cells (negative control, corresponding to 0% editing) and 4) Sus h1.7s-K1395R cells (positive control, corresponding to 100% editing). Cells of group 1 and 2 were sorted based on the eGFP signal produced by the C-terminal P2A-eGFP fusion on 4λNDD. The V_rev_ for each cell was determined by I-V protocol. **Figure 4D** shows representative traces for all four conditions. Relatively large outward currents are evident in Sus h1.7s-K1395R cells and Sus h1.7s-WT cells transfected with g23-4λNDD, indicating the presence of edited channels. Untransfected Sus h1.7s-WT cells and those transfected with gScr-4λNDD showed much smaller outward currents, suggesting that expression of the scrambled gRNA and 4λNDD caused no detectable editing. The I-V curves of those four recordings are shown in **Figure 4E**. Cells transfected with g23-4λNDD exhibited a V_rev_ between those of WT and K1395R channels, indicating presence of a mixed population of WT and edited channels.

The shift of V_rev_ between external Na^+^ and K^+^ buffers (ΔV_rev_ = V_rev,Na_ - V_rev,K_) was used as an index of editing (see Supplemental Methods for details), and data obtained from three independent transfections are shown (**Fig. 4F)**. The distribution of ΔV_rev_ is tight for untransfected Sus h1.7s-WT and Sus h1.7s-K1395R cells. For cells transfected with g23-4λNDD, it is broad, ranging from values close to K1395R channels (consistent with substantial editing in some cells) to that of WT channels (consistent with little or no editing). Cells transfected with gScr-4λNDD showed a distribution of ΔV_rev_ similar to that of untransfected Sus h1.7s-WT cells, indicating no detectable editing (**Fig. 4F**). The mean ΔV_rev_ of untransfected Sus h1.7s-WT and Sus h1.7s-K1395R cells were 49.92 ± 0.77 mV and 1.36 ± 0.14 mV, respectively **(Table 4)**, while that for cells transfected with g23-4λNDD was 29.59 ± 1.76 mV. From these data we estimate an editing efficiency of 29 ± 3% **(Table 4)**. The RNA-level editing percentages were also determined for a small aliquot of sorted cells from each independent run. **Table 4** shows a high agreement with the physiological data, with an average of 33.2% editing for cells transfected with g23-4λNDD. The sequencing data also showed low off-target editing of the first “A” in the K1395 codon, consistent with the voltage-clamp data that did not detect inward Ca^2+^ currents (**Sup. Fig. 6A-C**).

**Table 4.** Reversal potential, K^+^ permeability, and editing efficacy of g23-WT and Scramble-WT transfected in suspension hNav1.7s WT stable HEK line.

|  | **n** | **mean ± se** |
|---|---|---|
| **ΔV<sub>rev</sub> (V<sub>Na</sub>-V<sub>K</sub>)** |  |  |
| h1.7s-K1395R | 110 | 1.36 ± 0.14 |
| h1.7s-WT | 65 | 49.92 ± 0.77 |
| h1.7s-WT+4XgScr/WT-λNDD | 64 | 50.35 ± 0.77 |
| h1.7s-WT+4Xg23-SA1/WT-λNDD | 84 | 29.59 ± 1.76 |
| **V<sub>Na</sub>** |  |  |
| h1.7s-K1395R | 110 | 4.06 ± 0.41 |
| h1.7s-WT | 65 | 45.96 ± 0.56 |
| h1.7s-WT+4XgScr/WT-λNDD | 64 | 43.52 ± 0.58 |
| h1.7s-WT+4Xg23-SA1/WT-λNDD | 84 | 29.26 ± 1.30 |
| **K<sup>+</sup> permeability** |  |  |
| h1.7s-K1395R | 110 | 1.14 ± 0.01 |
| h1.7s-WT | 65 | 0.17 ± 0.01 |
| h1.7s-WT+4XgScr/WT-λNDD | 64 | 0.17 ± 0.01 |
| h1.7s-WT+4Xg23-SA1/WT-λNDD | 84 | 0.45 ± 0.03 |
| **Ratio of edited channels** |  |  |
| h1.7s-K1395R | 110 | 1.00 ± 0.01 |
| h1.7s-WT | 65 | 0.00 ± 0.01 |
| h1.7s-WT+4XgScr/WT-λNDD | 64 | 0.00 ± 0.01 |
| h1.7s-WT+4Xg23-SA1/WT-λNDD | 84 | 0.29 ± 0.03 |
| **On-target editing (RNA sequencing)** |  |  |
| h1.7s-K1395R | 3 | 0.984 ± 0.008 |
| h1.7s-WT | 3 | 0.005 ± 0.003 |
| h1.7s-WT+4XgScr/WT-λNDD | 3 | 0.028 ± 0.023 |
| h1.7s-WT+4Xg23-SA1/WT-λNDD | 3 | 0.332 ± 0.038 |
| **Off-target editing (RNA sequencing)** |  |  |
| h1.7s-K1395R | 3 | 0.024 ± 0.007 |
| h1.7s-WT | 3 | 0.003 ± 0.001 |
| h1.7s-WT+4XgScr/WT-λNDD | 3 | 0.012 ± 0.006 |
| h1.7s-WT+4Xg23-SA1/WT-λNDD | 3 | 0.031 ± 0.003 |

Data were presented as mean ± SE.

### SDRE of Nav1.7 channels in human iPSC-SNs

Our ultimate goal was to determine whether rendering endogenous hNav1.7 channels permeable to K^+^ reduces neuronal excitability. We selected the adeno associated virus serotype 9 (AAV9) to deliver SDREs to neurons because of its neuronal tropism ^54–56^, including peripheral sensory neurons ^57,58^. We selected human induced pluripotent stem cell-derived sensory neurons (iPSC-SNs) as a human cell-based model system for testing because they are known to express Na_V_1.7 ^59–62^. Previously we showed that sensory neurons derived from C300, a human iPSC clone that carries the gain-of-function S241T mutation in Na_V_1.7, fired more action potentials when compared with sensory neurons derived from a control human iPSC line ^61^; therefore, we selected this line to examine the effects of SDRE reagents on excitability. Because of the limited cargo capacity of AAV, we reduced the number of gRNA repeats to two, while retaining all other components (**Fig. 5A**).

Infection of our iPSC-SNs resulted in robust and specific mRNA editing in a time-dependent manner. Weak GFP signal was detected around Day 5 post infection (not shown) and gradually increased over time (**Sup. Fig. 7**). Average on-target editing efficacy, as judged by Sanger sequencing, was 34% for of AAV9.g23-4λNDD at 4 weeks post infection, and 47% at 6 weeks post infection (**Fig. 5B**), consistent with a slow development of the GFP signal **(Sup. Fig. 7)**. No editing was detected in iPSC-SNs infected with the virus expressing a scrambled gRNA (AAV9.gScr-4λNDD).

To examine editing of hNa_V_1.7 channels in iPSC-SNs at the functional level, voltage-clamp recordings were performed at 4-6 weeks post infection. Unlike our HEK-293T cell system, iPSC-SNs express multiple Na_V_ channel isoforms in addition to Na_V_1.7 ^61,63^, and this confounds the calculation of the fraction of edited channels. Because K1395R are partially resistant to TTX **(Sup. Fig. 3)**, a low concentration of TTX (200 nM) was included in the bath solution to facilitate the detection of edited channels as well as to reduce series resistance artifacts by decreasing the magnitude of the total currents. Due to long neurites of iPSC-SNs in extended culture, a modified pre-pulse protocol was used to attenuate space clamp artifacts ^64,65^, and currents were recorded in external Na^+^ solution (containing 200 nM TTX) followed by recordings in external K^+^ solution (no TTX).

Representative traces from cells infected with inactive (gScr-4λNDD) and active (g23-4λNDD) reagents are shown in **Fig. 5C**, with the pre-pulse portion being omitted for clarity. In Na^+^-based external solution, a depolarization to +20 mV elicited a ∼4-nA inward current in the cell expressing gScr-4λNDD (**Fig. 5C**, top left), but a fast-activating outward current (∼1 nA) in the cell expressing g23-4λNDD (**Fig. 5C**, top right). The outward current observed in the latter cell is consistent with the presence of edited Na_V_1.7 channels and the resulting shift in the V_rev_ due to the increased K^+^ permeability of the edited channels (**Fig. 5C**). Consistent with this interpretation, the cell expressing gScr-4λNDD produced small inward current at -20 mV after switching to external K^+^ solution due to the low K^+^ permeability of WT Na_V_1.7 channels (**Fig. 5C**, bottom left), whereas the same stimulus elicited a substantially larger inward currents in the cell expressing g23-4λNDD (**Fig. 5C**, bottom right) because of the high K^+^ permeability of edited Na_V_1.7 channels. The mean ΔV_rev_ was 59.2 ±1.46 mV in cells expressing gScr-4λNDD and 17.59 ± 1.76 mV in cells expressing g23-4λNDD (**Fig. 5D**, **Table 5**). The markedly reduced ΔV_rev_ in cells expressing the active g23-4λNDD reagent indicates the presence of edited Na_V_1.7 channels, which is consistent with the sequencing results **(Fig. 5B)**.

**Table 5.** Reversal potentials measured from AAV infected human iPSC-SNs.

|  | **n** | **V<sub>rev,Na</sub>** | **V<sub>rev,K</sub>** | **ΔV<sub>rev</sub>** |
|---|---|---|---|---|
| **AAV9.gScr-WT λNDD** | 15 | 54.57 ± 1.35 | -4.64 ± 0.81 | 59.21 ± 1.46 |
| **AAV9.g23-WT λNDD** | 16 | 23.21 ± 1.55* | 5.62 ± 0.60* | 17.59 ± 1.76* |

\* *p* < 0.05, AAV9.g23/WT-λNDD vs AAV9.gScr/WT-λNDD by two sample t test

To determine whether editing in iPSC-SNs was specific to Na_V_1.7, we sequenced other sodium channel isoforms from infected cells. Although Na_V_ channels are highly conserved at the amino acid level in the sequence surrounding our target codon (K1395 in hNa_v_1.7), they exhibit substantial nucleotide sequence divergence, mostly due to changes at synonymous positions (**Fig. 5E**). These differences introduce mismatches that likely limit guide RNA binding and editing. We examined editing at the corresponding lysine codon in other Na_V_ channels that we could detect by PCR in these cells (1.1, 1.2, 1.3, 1.5 and 1.6). Sequencing revealed that editing was entirely restricted to Na_V_1.7 (**Fig. 5E**), with no detectable editing in the other isoforms. These findings reinforce the specificity of the SDRE reagents and highlight a potential advantage of this approach over conventional, protein-level sodium channel blockers.

### Expression of edited Na_V_1.7 channels attenuates excitability of human iPSC-SNs

Expression of K1395R channels is expected to attenuate neuronal excitability, as supported by recordings from rat DRG neurons over-expressing Nav1.7s-K1395R channels (**Sup. Fig. 4D-G**). To examine whether an active SDRE reagent can produce enough edited endogenous Nav1.7 channels to reduce neuronal firing, we performed current-clamp recordings on iPSC-SNs 5-6 weeks post infection with inactive or active reagents (**Fig. 6**). The average RMP was similar between cells expressing either construct (gScr-4λNDD = 59.5 ± 1.3 mV; g23-4λNDD = -57.3 ± 1.1 mV, **Table 6**). Representative action potentials evoked by a series of 200-ms stimuli (**Fig. 6A**) or 2-ms stimuli (**Fig. 6D**) showed a reduced action potential peak in cells expressing g23-4λNDD, with a near 40% reduction in amplitude, compared to cells expressing gScr-4λNDD (**Fig. 6B** and **6E**, **Table 6**). The current threshold for evoking action potentials by 200-ms stimuli was 37% higher in cells expressing g23-4λNDD (183 ± 25 pA, p < 0.05) vs. gScr-4λNDD (134 ± 20 pA) (**Fig. 6C**, **Table 6**). The threshold for evoking action potential using 2-ms stimuli was not significantly different between neurons expressing the active vs. inactive reagents (**Fig. 6F**, **Table 6**). From these data we concluded that the K1395R edited channels reduced action potential amplitude and increased the threshold stimulus for sustained depolarizations.

**Figure 6.**
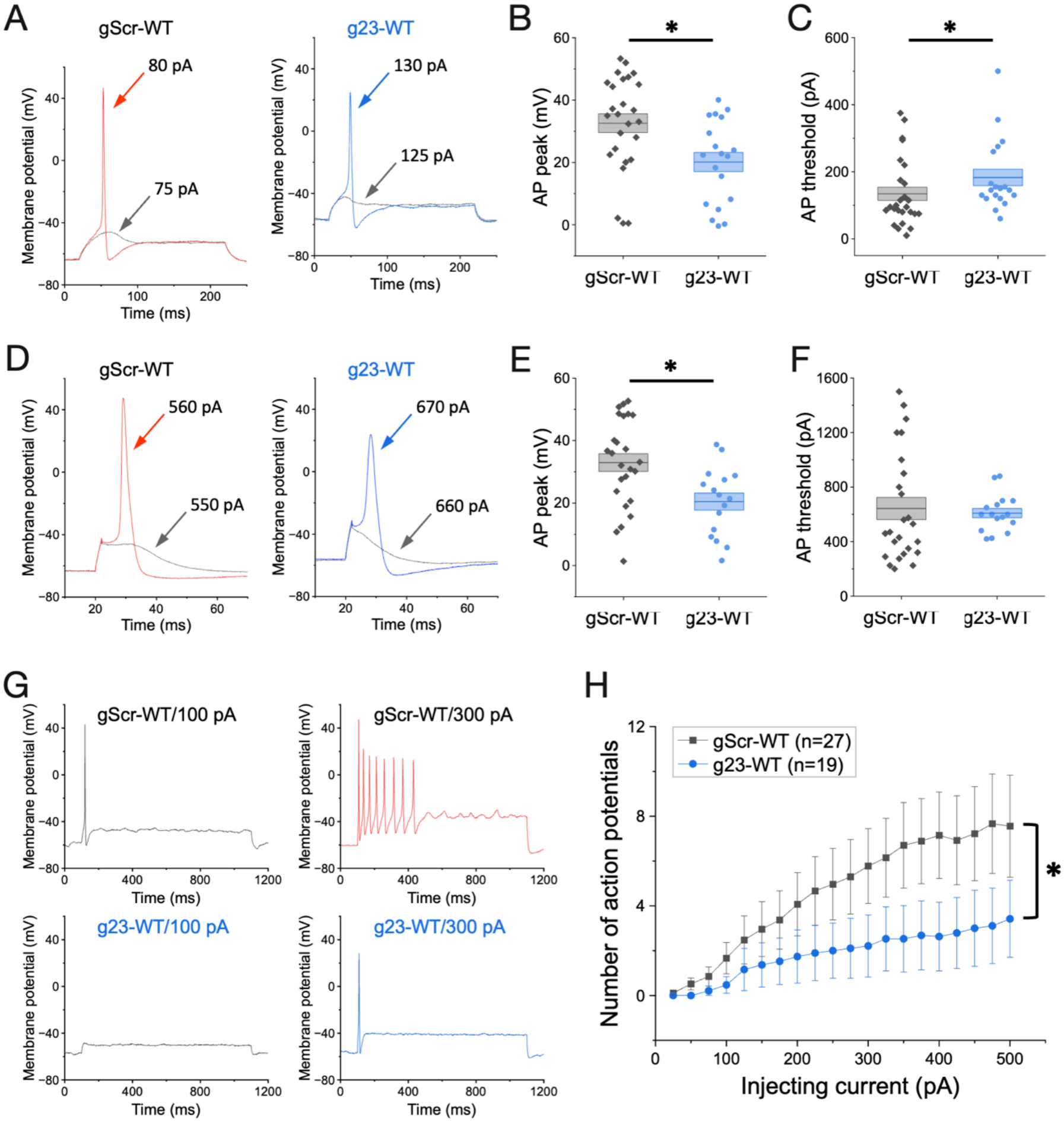
Active SDRE reagent AAV9.g23-4λNDD-WT attenuated excitability of iPSC-SNs. **A)** Representative action potentials (AP) evoked by 200-ms step current injections in iPSC-SNs infected with gScr-4λNDD-WT (left panel) or g23-4λNDD-WT (right panel). AP peak amplitude in cells infected with g23-4λNDD-WT is smaller than that in cells infected with gScr-4λNDD-WT. **B)** Distribution of AP peak amplitude. The average AP peak amplitude is significantly reduced in cells infected with g23-4λNDD-WT when compared with that in cells infected with gScr-4λNDD-WT. **C)** Current threshold to evoke AP, the average AP threshold is higher in cells expressing g23-4λNDD-WT when compared with cells expressing gScr-4λNDD-WT. **D)** Representative action potentials (AP) evoked by 2-ms step current injections in iPSC-SNs infected with gScr-4λNDD-WT (left panel) or g23-4λNDD-WT (right panel). **E)** Distribution of peak amplitude of AP evoked by 2-ms stimuli. The average AP peak amplitude in cells infected with g23-4λNDD-WT is significantly smaller than that in cells infected with gScr-4λNDD-WT. **F)** Threshold for AP evoked by 2-ms stimuli. There is no significant difference between iPSC-SNs infected with gScr-4λNDD-WT and cells infected with g23-4λNDD-WT. **G)** Representative current-clamp recordings evoked by sustained 500-ms current injections (100 and 300 pA) in individual iPSC-SNs expressing gScr- or g23-4λNDD-WT reagents at resting membrane potential (RMP). **H)** Mean firing frequency of iPSC-SNs infected with gScr- or g23-4λNDD-WT SDRE reagents in response to a series of sustained current injections ranging from 25 to 500 pA with 25-pA increments at RMP. Statistical analysis on firing frequency was performed based on area under the curve (AUC). Cells expressing gScr-4λNDD-WT SDRE reagent fired more APs while compared with cells expressing g23-4λNDD-WT. Data are presented as mean ± s.e., * indicates p < 0.05, g23-WT vs gScr-WT by Mann-Whitney test.

**Table 6.**
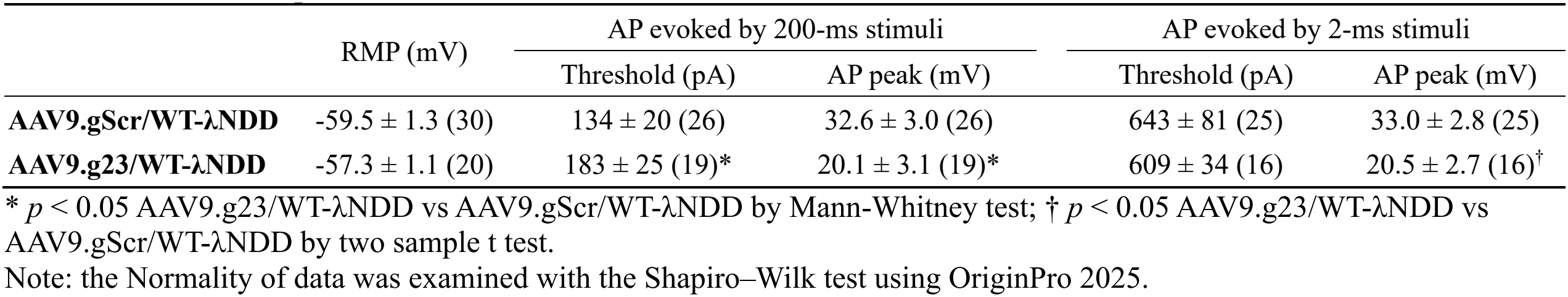
Current clamp data on AAV infected human iPSC-SNs.

|  | RMP (mV) | AP evoked by 200-ms stimuli |  | AP evoked by 2-ms stimuli |  |
|  |  | Threshold (pA) | AP peak (mV) | Threshold (pA) | AP peak (mV) |
|---|---|---|---|---|---|
| **AAV9.gScr/WT-λNDD** | -59.5 ± 1.3 (30) | 134 ± 20 (26) | 32.6 ± 3.0 (26) | 643 ± 81 (25) | 33.0 ± 2.8 (25) |
| **AAV9.g23/WT-λNDD** | -57.3 ± 1.1 (20) | 183 ± 25 (19)* | 20.1 ± 3.1 (19)* | 609 ± 34 (16) | 20.5 ± 2.7 (16)<sup>†</sup> |

\* *p* < 0.05 AAV9.g23/WT-λNDD vs AAV9.gScr/WT-λNDD by Mann-Whitney test; † *p* < 0.05 AAV9.g23/WT-λNDD vs AAV9.gScr/WT-λNDD by two sample t test.
Note: the Normality of data was examined with the Shapiro–Wilk test using OriginPro 2025.

Beyond the effect on single action potentials, we next explored the influence of edited channels on repetitive firing. The ability of iPSC-SNs to generate trains of action potentials in response to increased stimulus strength was measured by a series of 1-s step current injections from 25 to 500 pA **(Fig. 6G**, **6H)**. Neurons expressing g23-4λNDD generated fewer action potentials than those that expressed gScr-4λNDD (AUC is 2229 ± 659 A.U. for gScr-4λNDD and 891 ± 541 A.U for g23-4λNDD, P < 0.05). These data indicate that the expression of the active SDRE reagents significantly attenuates neuronal excitability by making the K1395R edit in endogenous Na_V_1.7 channels.

## Discussion

We have developed a site-directed RNA editing approach to alter the ion selectivity of human Na_V_1.7 channels, making them equally permeable to Na^+^ and K^+^, but not Ca^2+^. A challenge with this approach is that the target Lysine codon (K1395) has adenosines at the first two positions and we only want to edit the second to avoid generating channels that are permeable to the three cations. To overcome this hurdle, an *in vitro* selection assay was developed which permitted the identification of gRNAs that efficiently, and selectively, edited the second adenosine and not the first one. To enhance the translational potential of this approach, we tested a lead SDRE reagent in human iPSC-SNs as a New Alternative Model (NAM) for pre-clinical research. Voltage-clamp recordings and sequencing confirmed the presence of edited endogenous Na_V_1.7 channels in these neurons, and current-clamp recordings demonstrated attenuated excitability. In addition, although we could detect six different Na_V_ isoforms in these cells, only messages encoding Na_V_1.7 were edited, demonstrating the selectivity of the approach. By showing that RNA editing can be used to selectively and efficiently alter the ion selectivity of a Na_V_ channel, thereby attenuating neuronal excitability by creating a counter current, we hypothesize that this approach could be developed into an analgesic. Furthermore, by adapting the gRNAs to target other channel isoforms, it may have wider applications for diverse excitability disorders.

Using SDRE to control excitability represents a paradigm shift on multiple levels. First, instead of blocking the machinery for excitability, it seeks to reprogram the instructions for how it is built, providing programmed alterations to its function. Standard approaches towards modulating hyperexcitability tend to rely on the identification of small molecules to block specific ion channels ^5,7^. Because ion channels, and Na^+^ channels in particular, are key players in diverse and essential physiological modalities, isoform specificity is a critical characteristic for blockers ^11^. However, isoform specificity is difficult to achieve because key structural features of channels, such as the ion permeation pathway and the gating machinery, are highly conserved across family members ^10^. The genetic instructions encoding these features are much less conserved due to variation at silent positions within codons, allowing the design of highly specific RNA editing reagents. Beyond specificity, channel block by small molecules mainly focuses on a single, albeit important, feature of channels: ion conduction ^3,5–7^. As such, channel block is an all-or-nothing approach. SDRE, on the other hand, will permit a far more nuanced manipulation of channels and circuits by altering characteristics such as gating kinetics, voltage-dependence, subunit specificity, post-translational modification status, or, as in the case of this study, ion selectivity.

SDRE offers an additional benefit, which is that it results in changes to the channel properties in all neuronal compartments, and is thus not limited by challenges of crossing the blood brain barrier. The recoding of the channel protein occurs at the level of protein translation, but the delivery and distribution of the edited channel protein follow the intracellular pathways that regulate wild-type channels. By contrast, high specificity of small molecule Na_V_ blockers when achieved has been associated with impaired penetrance to the CNS ^66–68^.

Beyond comparisons with small molecule blockers, SDRE offers further advantages. CRISPR-based gene editing, for example, produces permanent changes in the target and this can be problematic in long-lived cells like neurons ^69,70^. SDRE, by working on the mRNA-level, offers the promise of transient and tunable interventions. Ironically, most applications for SDRE to date have focused on correcting pathogenic mutations^46,71–73^, perhaps not its best application ^25,27^. Neuropathic pain following tissue or nerve injury, or associated with metabolic disorders, are examples where the target is protein function, not a genetic mutation, and an RNA-based approach is attractive based on the expected duration of the effect. Small molecules are cleared from the system in hours, and CRISPR-based changes would be permanent. RNA-based changes fall between these extremes: editing persists for as long as the editing enzyme and gRNA are expressed, since newly transcribed mRNA is edited as it is made, and once their expression ceases the effect decays with the turnover of the edited transcripts and the proteins they encode, likely over days to weeks.

Although it has long been known that changing DEKA→DERA alters Na_V_ ion selectivity, the concept of using this change as a therapeutic intervention is novel. We show that this change affects Na_V_1.7 in the expected way and that it reduces excitability in human iPSC-SN’s. Human iPSC-derived neurons, compared to native human cells, provide a scalable and abundant NAM for pathophysiological mechanistic studies and in pre-clinical drug development programs^74–76^. In the context of studies of Na_V_1.7, human iPSC-SNs have advanced our understanding of the effects of gain- and loss-of-function mutations in this channel ^59,61,77,78^. These studies show that the utility of iPSC-SN as a NAM in the discovery and development of new analgesics is a valid approach. It is noteworthy that success in selective and efficient reduction of excitability in human-based neuronal preparations proved to be a better predictor of clinical analgesic outcomes of Na_V_ blockers^79,80^, and for tailoring personalized treatment for patients with specific mutations^81^.

Although our SDRE approach has the potential to overcome many of the challenges of small molecule inhibitors of ion channels for the treatment of excitability disorders, there are limitations to consider. As with any gene therapy approach, the delivery of SDRE to target tissue will be initially done using viral vectors, for example adeno associated virus (AAV), an approach which is in current use in FDA-approved clinical therapies. Our data using AAV9 to deliver SDREs to iPSC-SN, and published data demonstrating successful delivery of a variety of cargo, including an SDRE to the CNS^45^ has shown promise that such an approach is feasible. However, AAV-mediated therapeutics have come under scrutiny after the reported death of a few recipients of this treatment ^82,83^. Thus, testing for durability and toxicity of AAV-SDRE treatment is essential for the advancement of this therapeutic approach. Alternative methods for delivery of SDRE in the form of mRNA could be achieved using lipid nanoparticles (LNP), for example as has been done for the COVID vaccine^84^. In addition, the delivery of chemically modified ASO’s by LNPs to recruit endogenous ADARs to make the same edit is an attractive alternative approach. However, delivering LNP-cargo to specific neuronal targets is currently a challenge that needs to be overcome^85^.

Next steps will be to test the efficacy of the change on reducing excitability in native human DRG neurons and the extent of editing required to produce an analgesic effect in animal models. Beyond Na_V_1.7, the same codon change could be used to alter other Na_V_’s as an approach to hyperexcitability. For example, in the context of DRG neurons and pain, Na_V_1.8 might be an attractive target ^9,86,87^. Our approach could be easily adapted to deliver two or more gRNAs that can be acted upon by the delivered 4λNDD. For epilepsy, paramyotonia in muscle, and Long QT syndrome in cardiac muscle, other Na_V_’s could be targeted ^88–90^. The *in vitro* selection assay that was optimized for hNav1.7 channel here could be replicated to identify efficient and selective gRNAs for the other channels. Overall, this work provides a proof-of-principle for using RNA editing as a therapeutic tool to fine-tune protein function. This strategy opens new possibilities for treating excitability disorders without permanent genetic modification.

## Acknowledgements

This work was supported by the National Institute of Neurological Disorders and Stroke (NINDS) through the NIH/HEAL initiative, grant 4U19NS126038-2.

