## Supplementary material for "Site-directed RNA editing of Na_V_1.7 alters ion selectivity and attenuates neuronal excitability": Materials and Methods and supplemental figures

### Nav1.7 channel plasmids and cell lines

Wild type Human Nav1.7S (tetrodotoxin-sensitive, carrying the neonatal exon 6, E6N and short exon 11) was cloned into a mammalian expression vector[1]. The *pcDNA3-EGFP-2A-$Na_V1.7$* plasmid was previously described[2]. An eGFP and 33-amino-acid ‘StopGo’ 2A linker cassette[3–5] was cloned in-frame with the human $Na_V1.7$ ATG codon by Mega mutagenesis, so that eGFP and the $Na_v1.7$ channel are produced as independent proteins from one transcript. K1395R, K1395E and K1395G substitutions were introduced with the QuikChange Lightning kit (Agilent).

The untagged WT hNav1.7S plasmid (*pcDNA3-$Na_V1.7$)* was used to introduce K1395R (QuikChange II XL). HEK293 lines stably expressing WT or K1395R channels (hNav1.7s-WT and hNav1.7s-K1395R) were generated by Geneticin selection.

Both stable lines were then adapted to suspension culture. Cells maintained in 90% DMEM/F-12, 10% fetal bovine serum were weaned onto serum-free Expi293 medium (Gibco) by stepwise increases (starting at 10 or 25%) until they grew in 100% Expi293 medium with Geneticin (500 μg/ml). Cells were dissociated with StemPro Accutase (ThermoFisher), resuspended in 30 ml Expi293 medium and cultured in vented PETG Erlenmeyer flasks (ThermoFisher) on an orbital shaker (19 mm diameter) at 125 rpm in a 37°C incubator with ≥80% humidity and 8% $CO_2$. Cultures were seeded at $\geq 3 \times 10^5$ cells/ml in the presence of Geneticin (500 μg/ml) unless specified otherwise, and passaged at 2-3 $\times 10^6$ cells/ml by centrifugation (900 rpm, 3 min), Accutase dissociation and resuspension in fresh medium. The adapted lines were named Sus h1.7s-WT and Sus h1.7s-K1395R.

### Manual voltage-clamp recordings of K1395 mutant channels in transiently-transfected HEK293 cells.

The GFP-2A-$Na_V1.7$Sns WT or K1395 mutant constructs (K1395E, K1395G, K1395R) were transiently transfected into HEK 293 cells with Lipofectamine™ 2000 (Invitrogen). Twenty-four hours later, whole-cell voltage-clamp recordings were made from green cells with an Axopatch 200B amplifier (Molecular Devices) at room temperature (~20-22°C). Pipette potential was zeroed before seal formation and liquid junction potential was not corrected. Capacity transients were canceled and voltage errors minimized with 80–90% series resistance compensation. Whole-cell configuration was achieved in NaCl-based extracellular solution (NaCl-bath). Patches with small leak currents and inward $Na^+$ currents (>1 nA for WT and K1395R, >500 pA for K1395E and K1395G) were used for gating or permeability studies. Currents were acquired with Clampex 10.7, sampled at 50 or 100 kHz and filtered at 5 kHz.

The pipette solution contained (in mM): 140 KF, 10 NaCl, 1 EGTA, 10 dextrose, and 10 HEPES, pH 7.3 with KOH (adjusted to 305 mOsmol/L with sucrose). The NaCl-based bath solution (NaCl-bath) contained (in mM): 140 NaCl, 3 KCl, 1 $MgCl_2$, 1 $CaCl_2$, 10 dextrose, 10 HEPES, pH 7.40 with NaOH (adjusted to 315 mOsmol/L with sucrose). Selectivity to $K^+$ and $Ca^{2+}$ was assessed from shifts in reversal potential ($V_{rev}$) after replacing extracellular $Na^+$ with $K^+$ and $Ca^{2+}$, respectively. For $K^+$ selectivity, extracellular NaCl was replaced with an equivalent concentration of KCl, pH 7.40 with KOH (KCl-bath, total KCl 143 mM); for $Ca^{2+}$ selectivity, it was replaced with 100 $CaCl_2$, pH 7.40 with Tris base ($CaCl_2$-bath, total $CaCl_2$ 101 mM).

Current–voltage (I-V) relationships were recorded ~6 min after break-in by plotting peak inward current against test potential. Conductance was calculated as $G = I/(V-V_{rev})$, where $V_{rev}$ is the reversal potential, determined for each cell individually. Activation curves were fit with a Boltzmann function:

$$G = G_{max}/(1 + exp[(V_{1/2,act} - V)/k])$$

where $G_{max}$ is maximal sodium conductance, $V_{1/2,act}$ is the potential of half-maximal activation, V is the test potential, and $k$ is the slope factor.

Steady-state fast inactivation was measured with 500-ms pre-pulses (−140 to −10 mV, 10-mV increments) followed by a 40-ms test pulse to −20 mV. Peak currents were normalized to the maximal peak current (Imax) and fit with a Boltzmann function:

$$I/I_{max} = R_{resist} + (1 - R_{resist})/(1 + exp[(V - V_{1/2,fast})/k])$$

where V is the pre-pulse potential, $V_{1/2,fast}$ the inactivation midpoint and $R_{resist}$ the fraction of channels resistant to fast inactivation.

After recordings of IV and fast inactivation in NaCl-bath, ~8 ml KCl-bath or $CaCl_2$-bath was superfused to replace the NaCl-bath, and IV was recorded ~15 min after break-in to assess selectivity to $K^+$ and $Ca^{2+}$. The permeability to $K^+$ and $Ca^{2+}$ was expressed as the ratio of the permeability of $Na^+$ using equations derived from the extended Goldman-Hodgkin-Katz equation.

For permeability of $K^+$,

$$P_K/P_{Na} = [Na]_1 \times exp(\Delta V/\alpha)/([K]_2 - [K]_1 \times exp(\Delta V/\alpha))$$

For permeability of $Ca^{2+}$,

$$P_{Ca}/P_{Na} = (([Na]_1 + P_K/P_{Na} \times [K]_1) \times exp(\Delta V/\alpha) - P_K/P_{Na} \times [K]_2)/(4 \times ([Ca]_2 - exp(\Delta V/\alpha) \times [Ca]_1)$$

Subscripts 1 and 2 indicate concentrations in NaCl-bath and in KCl-bath (for $P_K/P_{Na}$ calculation) or $CaCl_2$-bath (for $P_{Ca}/P_{Na}$ calculation). $\Delta V$ is the difference between the reversal potential of KCl-bath or $CaCl_2$-bath and that of NaCl-bath, corrected for liquid junction potentials estimated in Clampex 10.7. $\alpha = RT/F = 25.4$ mV at ~22°C.

Sensitivity of WT and K1395 mutant channels to TTX and ProTx-II[6] was assessed by comparing peak currents evoked every 10 s by single steps from -120 to -10 mV before and after superfusion of TTX (1 µM) or ProTx-II (10 nM), applied once the amplitude was stable. For WT and K1395R, which are sensitive to both blockers, the two were tested in separate cells; for the TTX-resistant K1395E and K1395G, ProTx-II was applied after TTX in the same cell.

Data were analyzed in Clampfit 10.7 (Molecular Devices), Fitmaster (HEKA Elektronik GmbH) and Origin 2024b (Microcal Software) and are presented as means ± SE unless stated otherwise. Normally distributed samples were compared by one-way ANOVA with Tukey post hoc test; otherwise the Kruskal-Wallis test was used.

### Isolation and transfection of DRG neurons

All procedures followed the guidelines of the Veterans Administration Connecticut Healthcare System and Yale University. DRGs from male and female 4–8 week old Sprague-Dawley rats were harvested, dissociated and cultured as previously described[7]. Neurons were transfected with WT or K1395R hNav1.7S, recovered in calcium-free DMEM, fed with DRG medium containing nerve growth factor and glial cell line-derived neurotrophic factor (50 ng/ml each) and maintained at 37°C in 95% air/5%$CO_2$ (v/v) until recording.

### Voltage-clamp recording in DRG neurons

Recordings were made 18-48 hr post-transfection at 20 ± 1°C as described above, with 85–90% series resistance compensation, from small-diameter (20-30 µm) green neurons without apparent neurites; liquid junction potential was corrected only for permeability analysis. Neurons were held at -100 mV and currents were acquired 6 min after break-in. The pipette solution was as above, adjusted to 315 mOsmol/L. The NaCl-based bath contained (in mM): 140 NaCl, 3 KCl, 1 $MgCl_2$, 1 $CaCl_2$, 10 HEPES, 5 CsCl, 20 TEA·Cl, 0.1 $CdCl_2$ and 4 4-aminopyridine, which with TEA·Cl and CsCl blocks endogenous potassium currents, pH 7.4 with NaOH (327 mOsmol/L); in the KCl-based bath the 140 mM NaCl was replaced with KCl.

To examine the $K^+$ permeability of WT and K1395R channels, neurons were held at −100 mV and I-V relationships were measured 6 min after break-in with 100-ms steps (-80 to +60 mV, 5-mV increments, 5-s intervals), followed by steady-state fast inactivation. The NaCl-based solution was then replaced with the KCl-based solution and the same protocol applied. ProTx-II (10 nM) was tested on K1395R in the KCl-based solution to exclude endogenous sodium currents, and on WT in the NaCl-based solution because of the low permeability of WT to $K^+$. This concentration gives Nav1.7-selective inhibition[6]. Only cells with small or no Nav1.8/Nav1.9 currents were used for activation and fast inactivation analysis, performed as for HEK 293 cells.

### Current-clamp recordings in cultured DRG neurons

Current-clamp recordings were made 18-30 hr post-transfection from GFP-positive small-diameter DRG neurons (20-30 μm) at 20 ± 1°C, within an hour of transferring coverslips to the chamber. Signals were filtered at 10 kHz (low-pass Bessel) and digitized at 50 kHz with a HEKA EPC10-double amplifier. Pipettes (<1.2 MΩ) were filled with (in mM): 140 KCl, 5 HEPES, 0.5 EGTA, 3 Mg-ATP, 10 dextrose; pH 7.3 with KOH (310 mOsm). The bath contained (in mM): 140 NaCl, 3 KCl, 2 $MgCl_2$, 2 $CaCl_2$, 10 HEPES, 10 dextrose; pH 7.3 with NaOH (320 mOsmol/L). Pipette potential was zeroed before seal formation and voltages were not corrected for liquid junction potential.

Only cells with a stable membrane potential (<10% variation) were analyzed. Resting membrane potential (RMP) was measured without current injection. Action potential (AP) firing rate was the number of APs (spikes exceeding 0 mV) evoked by 500-ms incremental depolarizing steps applied at RMP, and current threshold was determined with 200-ms steps in 5-pA increments. Input resistance ($R_{in}$) was the slope of a linear fit to responses to hyperpolarizing steps from –5 to –40 pA in 5-pA increments.

Data were analyzed and presented as above, with significance assessed for normally distributed samples by the two-sample student *t* test.

### Selection assay

Improved gRNAs were selected from a randomized pool using an *in vitro* selection assay adapted from the one we previously developed[8]. DNA substrates were assembled from two synthetic oligonucleotides **(Sup. Table 3)**: a target oligo carrying a T7 promoter, a universal forward primer and the target region; and a guide oligo carrying the randomized gRNA region flanked by the two BoxB hairpins and a universal reverse primer. The gRNA region was synthesized (IDT) as a hand-mixed pool in which every position contained the base complementary to the target 91% of the time and each non-complementary base 3% of the time; the position opposite the target adenosine was an even 50:50 mixture of T and C, providing an internal control for selection. The two oligos were annealed and extended in a 20 µl PCR [0.5 µM target oligo, 1.5 µM guide oligo, 1 mM dNTPs] with Vent (exo–) polymerase [0.04 U/µl] (NEB; 30 cycles, 55 °C annealing for 30 s). Gel-purified products (Monarch, NEB) were amplified in a 2-step PCR [0.8 ng template, 375 nM each synthesis primer, 50 µM dNTPs in 40 µl] with Vent (exo–) [0.02 U/µl] (98 °C 30 s; 30 × [98 °C 10 s, 72 °C 30 s]; 72 °C 10 min), column purified and verified by Sanger sequencing (Azenta Life Sciences). Up to 1 µg of template was transcribed with the T7-FlashScribe kit (CellScript) for 2 h at 37 °C followed by DNase I treatment (2 µl, 1 h at 37 °C); the reaction was then brought to 200 µl and digested with two sequential 4 µl additions of DNase I (NEB, 2 h each at 37 °C). RNA was recovered by phenol:chloroform:isoamyl alcohol extraction, precipitated overnight at –20 °C with 7.5 M LiCl, washed twice with ice-cold 70% ethanol and resuspended in 30 µl of water. Complete removal of template DNA was confirmed by running the non-selective PCR described below directly on ~1 ng of RNA.

Editing reactions were set up in Q200 buffer [50 mM Tris pH 7.0, 200 mM potassium glutamate, 20% (w/v) glycerol] supplemented with PMSF [5 mM], DTT [5 mM], tRNA [0.5 µg/µl], RNase inhibitor [1 U/µl] (NEB) and protease inhibitor (cOmplete EDTA-free, Roche). To favor intramolecular folding, the RNA was heated to 95 °C for 1 min, transferred immediately to ice and added to a final concentration of 2.25 nM in 50 µl. Reactions were incubated at 32.5 °C for 2 h with a range of protein extract (2–0.015 µg total protein) prepared from HEK-293T cells overexpressing recombinant 4λNDD-WT, and RNA was recovered as above.

cDNA was synthesized with the AccuScript High Fidelity RT-PCR kit (Agilent) and the universal reverse primer: RNA and primer were denatured at 72 °C for 5 min and annealed at 25 °C for 5 min, then DTT [10 mM], RNase inhibitor (NEB) and reverse transcriptase were added and the reaction incubated at 42 °C for 1 h. Overall editing across the pool was monitored by a non-selective 2-step PCR [2 µl cDNA, 200 nM each universal primer, 50 µM dNTPs, 1× Taq buffer, Taq polymerase in 25 µl] (98 °C 30 s; 25 × [98 °C 10 s, 72 °C 30 s]; 72 °C 10 min); the 238 bp product was gel purified and Sanger sequenced.

Molecules edited at the second adenosine of the K1395 codon were separated from unedited and mis-edited molecules by Amplification Refractory Mutation System (ARMS) PCR [3 µl cDNA, 1 µM hNav_ARMS_PCR_-1C_fwd primer, 200 nM universal reverse primer, 50 µM dNTPs, 1× Taq buffer without $Mg^{2+}$, 1 mM $MgSO_4$, Vent polymerase in 25 µl] (95 °C 2 min; 22 × [95 °C 30 s, 72 °C 1 min]; 72 °C 5 min). The ARMS product (~200 bp) was used directly as template for substrate regeneration.

Selected guides were recovered and re-linked to an unedited target in three sequential PCRs. (i) Guide amplification: the ARMS product (1 µl of a 1:10 dilution) was amplified in 40 µl [375 nM hNav_Reg_fwd primer, 375 nM universal reverse primer, 50 µM dNTPs, 1× ThermoPol buffer, 0.5 µl Vent polymerase] (98 °C 30 s; 30 × [98 °C 10 s, 60 °C 30 s, 72 °C 30 s]; 72 °C 5 min); this step also removes the edited target region, so each round begins with an unedited target. (ii) Guide annealing: the gel-purified 152 bp amplicon was annealed to a fresh target oligo in 20 µl [1 µM target oligo, 1× ThermoPol buffer, 1 mM dNTPs, 0.4 µl Vent polymerase] (98 °C 30 s; 30 × [98 °C 10 s, 55 °C 30 s, 72 °C 45 s]; 72 °C 5 min). (iii) Full-length amplification: 0.8 ng of the gel-purified 246 bp product was amplified with the synthesis primers as described for construct assembly. Regeneration of an unedited target adenosine was confirmed by Sanger sequencing before the product was used for the next round of transcription. After each round, editing at the target and off-target adenosines was quantified from the non-selective PCR product by Sanger sequencing, and the composition of the guide pool was monitored by low-coverage MiSeq of the regenerated substrate.

### gRNA library cloning

The 50 most abundant gRNA sequences from the final round of selection were ordered as a single-stranded oPool library (IDT) and converted to dsDNA by second-strand synthesis with a reverse primer and Klenow polymerase [1× NEBuffer 2.1, dNTPs from a 10 mM stock, 1 µl Klenow (NEB) in 50 µl]. The pool and primer were denatured at 95 °C for 5 min, ramp-cooled to 51 °C at 0.1 °C/s, held for 5 min, cooled to 27 °C over 1 h for extension, denatured at 75 °C for 20 min and re-annealed by ramp cooling to 42 °C at 0.1 °C/s. The gel-purified product (Monarch, NEB) was assembled into the NdeI/XbaI-digested pU6Entry backbone by Gibson assembly (100 ng backbone, 5:1 insert:backbone molar ratio, 50 °C for 1 h) and transformed into E. coli. Colonies were picked and arrayed in 96-well format by the DNA Sequencing and Genotyping Facility (University of Chicago). Plasmid DNA was re-transformed into E. coli to ensure clonality and each gRNA was confirmed by Sanger sequencing (Azenta Life Sciences).

### Plasmids

In these plasmids each gRNA is transcribed from a human U6 promoter. For the two-plasmid screen, each U6-gRNA plasmid was co-transfected with pCDNA3.1-CMV–4λNDD–P2A–eGFP, so that eGFP served as a proxy for 4λNDD expression and allowed fluorescence-based sorting of transfected cells. For single-vector delivery, four tandem U6-gRNA copies were synthesized (Azenta) and subcloned into the NruI site of the CMV–4λNDD–P2A–eGFP plasmid, upstream of the CMV promoter (4×U6_gRNA-CMV_4λNDD_P2A_eGFP).

2×U6_gRNA-CMV_4λNDD_P2A_eGFP plasmids for AAV production were synthetized by Vector Builder and AAV9 preps were done by Penn Vector Core, University of Pennsylvania.

### gRNA editing efficiency evaluation in HEK293T cells.

HEK-293T cells constitutively expressing $hNa_V1.7$ were maintained in DMEM/F12 supplemented with 10% FBS and 1% penicillin/streptomycin at 37 °C and 5% $CO_2$. Cells were plated in 12-well plates at $4.5 \times 10^5$ cells per well (day 0). On day 1, 1.5 µg of plasmid DNA in 125 µl OptiMEM was combined with TransIT-LT1 (Mirus; 3 µl per µg DNA), incubated for 30 min at room temperature and added dropwise. eGFP expression was confirmed on day 2. On day 4, cells were detached with TrypLE (5 min at 37 °C), pelleted at 500 × g for 5 min, washed and resuspended in 250 µl ice-cold PBS + 3% BSA, and sorted on an S3e sorter (Bio-Rad); only the highest eGFP fraction (3K-10K AFU) was collected into 200 µl RNAlater (Thermo Fisher) and stored at –20 °C.

mRNA was isolated with the Magnetic mRNA Isolation Kit (NEB, S1550; 200 µl lysis and wash buffers, 50 µl beads, 40 µl elution buffer), a protocol optimized for fewer than $2 \times 10^4$ sorted cells. Complete removal of genomic DNA was confirmed by PCR directly on the RNA (hNav1.7_Target_K_fwd and hNav1.7_Target_K_rev primers); samples yielding a product were re-extracted. cDNA was synthesized with the Reliance Select kit (Bio-Rad) and the gene-specific hNav1.7_2.5kb_rev primer [1× buffer, 0.5 µM primer, 14 µl RNA, 1 µl reverse transcriptase in 20 µl] at 50 °C for 60 min, then 95 °C for 1 min. For Sanger analysis, undiluted cDNA was amplified [1× Phusion buffer, 50 µM dNTPs, 400 nM each hNav1.7_Target_K primer, 0.3 µl Phusion in 25 µl] (98 °C 30 s; 30 × [98 °C 10 s, 69 °C 30 s, 72 °C 30 s]; 72 °C 10 min) and the ~700 bp band was gel purified and sequenced with hNav1.7_seq_rev (Azenta Life Sciences). For MiSeq, the same cDNA was amplified in 40 µl under identical conditions with the hNav1.7_Target_K_nested primers and an annealing temperature of 65 °C; the amplicon was purified with magnetic beads and submitted to Azenta for paired-end MiSeq sequencing.

### Editing quantification from Sanger sequencing

Editing was quantified from Sanger chromatograms with a custom Python script (https://github.com/pipedq). Raw .ab1 traces were parsed with Biopython and the four fluorescence channels sampled at each called peak to build a matrix of per-base peak heights; because amplicons were sequenced with a reverse primer, traces were reverse-complemented in silico. At each adenosine, A-to-G editing was calculated as $G/(G + A) \times 100$, with on-target editing taken at the second adenosine of the K1395 codon and off-target editing at the first. A sample-specific limit of detection was derived from the same trace: for every non-guanosine position in two flanking windows (from position 100 of the read to 20 bases before the target codon, and from 26 bases after the target codon to 100 bases before the read end), the G channel intensity was expressed as a fraction of the total signal at that position, and the limit of detection was defined as the mean plus two standard deviations of this distribution. Values below this threshold were considered 0. Per-position peak matrices, editing percentages, target codon values and background statistics were written to an Excel workbook for each sample. Statistical analysis and sample comparison was done in Prism.

### Editing quantification from MiSeq sequencing

Illumina adaptors were added in a 2-step PCR [0.4 µl of a 1:100 template dilution in 40 µl, 375 nM each MiSeq primer, 50 µM dNTPs] with Vent (exo–) polymerase [0.02 U/µl] for the selection assay and Phusion [0.02 U/µl] otherwise, and libraries were sequenced with the Amplicon-EZ paired-end MiSeq service (Azenta Life Sciences). Reads were aligned to the reference sequence with Bowtie2, sorted and indexed with SAMtools, and analyzed with a custom Python script (https://github.com/pipedq). Reads were discarded if their CIGAR string contained an insertion or deletion, if the aligned read was shorter than the expected amplicon, or if they carried more than three mismatches to the reference outside the variable region. For each retained read the three bases aligned to the target codon were extracted and codon identities were tallied as a percentage of analyzed molecules, giving the frequencies of the AAG (unedited), AGG (on-target only), GAG (off-target only) and GGG (both) codons. A position-weight matrix was also generated by counting A, C, G and T at every aligned position, considering only bases with a Phred quality score $\geq 30$; this was used to determine base preference per position in the guide region during the selection assay and to rank the most enriched guide sequences. Statistical analysis and sample comparison was done in Prism.

### Generation of induced pluripotent stem cells (iPSCs)

Human iPSCs were previously generated at the Yale Stem Cell Center from blood of IEM patients carrying SCN9A mutations and of a phenotypically normal subject, using the CytoTune-iPS 2.0 Sendai Reprogramming Kit (Thermo Fisher Scientific)[9]. Subjects consented and the work was approved by the Yale Human Investigation Committee (HIC 0608001728). We used iPSC clone 300 (C300), which carries Nav1.7-S241T and is hyperexcitable[9]. iPSCs were maintained in mTeSR or mTeSR Plus (StemCell Technologies) for at least 3 passages before differentiation.

Differentiation of iPSCs into sensory neurons (iPSC-SNs) was done using Chrono Senso-DM kit (Cat#7007, Anatomic Incorporated)[10]. On day 4-5 after passage, iPSCs were dissociated with Versene (Gibco), centrifuged at 300 x g for 5 min, resuspended in mTeSR (~2 million cells in 5 ml with 10 µM Y-27632), seeded into a T25 flask precoated with Chrono Matrix 1 (Anatomic) and held at 37°C in a 95% air/5%$CO_2$ (v/v) for 20-24 h. Chrono Senso-DM cocktails 1-7 (Anatomic cat# 7007) were each mixed with

4.5 ml Basecamp differentiation basal medium (Anatomic) and applied every 24 h from DIV0 to DIV6. On DIV7, immature neurons were dissociated with Accumax (Sigma A7089), centrifuged at 400 x g for 5 min, resuspended in Chrono Senso-MM medium (Cat#7008, Anatomic Incorporated), and seeded at density of $\sim 2x10^5$ cells/well onto Biocoat Poly-D-Lysine/Laminin coverslips (Corning 354087) precoated with iMatrix 511-silk (Nippi). Medium was exchanged every two days and most iPSC-SNs matured by DIV21[10].

### AAV Infection of iPSC-SNs

AAV9 was used to infect iPSC-SNs. The construct carries two expression cassettes: two U6-driven gRNA copies and one CMV-driven 4λN-DD-P2A-eGFP. Virus encoding inactive (AAV9.2XgScr-4λNDD) or active (AAV9.2Xg23-4λNDD) SDRE reagent was produced by Penn Vector Core, University of Pennsylvania, and stored at -80°C.

Virus was diluted in prewarmed Chrono Senso-MM medium (240 μl/well), the external medium was aspirated and the virus-containing medium added dropwise. Cells were incubated for 2 h at 40°C (95% air/5%$CO_2$), then moved back to 37°C (95% air/5%$CO_2$) and cultured overnight. Hyperthermia enhances AAV infectivity[11,12], which we confirmed in pilot experiments. About 24 h later, 0.3-0.4 ml medium was added, cultures were fed every two days and expression was monitored by green fluorescence. Samples were collected 4 and 6 weeks post infection and editing of endogenous Nav1.7 was evaluated by RNA sequencing and electrophysiological recording.

### Voltage-clamp recordings of iPSC-SNs

The C300 human iPSC-SNs express multiple types of Nav channels, including Nav1.7 channels[9]. To test whether SDRE reagents edit endogenous Nav1.7 in iPSC-SNs $V_{rev}$ of infected, green iPSC-SNs was determined by whole-cell voltage-clamp (Axopatch 200B, Molecular Devices) at ~22°C in both NaCl-bath and KCl-bath, as described above, with 80–85% series resistance compensation and sampling at 50 kHz.

Because iPSC-SNs grown for several weeks have extensive neurites, a prepulse protocol was used to attenuate space-clamp error[9,13,14]. After break-in, cells were held at -80 mV, depolarized to -40 mV for 20 ms to inactivate most Nav channels in soma and neurites, then hyperpolarized to -130 mV for 10 ms to let somatic channels recover, before a series of 100-ms depolarizations (-80 to +65 mV, 5-mV increments, 5-s intervals). Because iPSC-SNs express multiple Nav subtypes, 200 nM TTX was added to the NaCl-bath to improve patch quality by reducing current amplitude and to increase the contribution of edited channels to $V_{rev}$ by blocking endogenous TTX-S channels, which the edited channels resist. The bath was then exchanged for KCl-bath without TTX and the same protocol applied to obtain $V_{rev}$ in KCl-bath ($V_K$). Expression of edited K1395R channels will shift $V_{rev}$ in NaCl/TTX-bath ($V_{Na}$) to the hyperpolarizing direction and $V_K$ depolarizing, and increase the inward current in KCl-bath; $\Delta V_{rev}$ ($V_{Na}$ - $V_K$) was therefore used to compare SDRE reagents: the smaller the $\Delta V_{rev}$, the more Nav1.7 channels edited. Because other Nav subtypes are present, true editing efficiency cannot be calculated as it was in HEK 293 cells, which lack appreciable endogenous Nav currents.

### Solutions for voltage-clamp recordings on iPSC-SNs

Intracellular solution (in mM): 140 KF, 10 NaCl, 10 HEPES, 1 EGTA, 10 Dextrose, pH 7.3 with KOH, 320 mOsm by sucrose.

NaCl-Bath (in mM) with TTX: 140 NaCl, 3 KCl, 1 $MgCl_2$, 1 $CaCl_2$, 10 HEPES, 20 TEA·Cl, 5 CsCl, 0.1 $CdCl_2$, pH 7.4 with NaOH, 4 4-Aminopyridine, 200nM TTX.

KCl-Bath (in mM): 143 KCl, 1 $MgCl_2$, 1 $CaCl_2$, 10 HEPES, 20 TEA·Cl, 5 CsCl, 0.1 $CdCl_2$, pH 7.4 with KOH, 4 4-AAminopyridine, no TTX.

### Current-clamp recordings of iPSC-SNs

Current-clamp recordings in iPSC-SNs were made 5 to 7 weeks post AAV infection, filtered at 10 kHz (low-pass Bessel) and digitized at 50 kHz with a HEKA EPC10-double amplifier. Pipettes (<2.0 MΩ) were filled with (mM): 140 KCl, 5 NaCl, 5 HEPES, 0.5 EGTA, 3 Mg-ATP, 10 dextrose; pH 7.3 with KOH (310 mOsm). The external solution was DMEM/F-12 (ThermoFisher) plus 10 mM HEPES, equilibrated by bubbling with 5%$CO_2$/95% $O_2$ for 20 min before recording. Pipette potential was zeroed before seal formation and voltages were not corrected for liquid junction potential.

RMP, AP firing rate and current threshold were measured as described for DRG neurons, except that 1-s depolarizing steps were used for firing rate. AP amplitude was measured at RMP or -70 mV with short (2 ms) stimuli to avoid contamination by the injected current.

Data were analyzed and presented as above, with significance assessed by the two-sample student *t* test for normally distributed samples and the Mann-Whitney test otherwise.

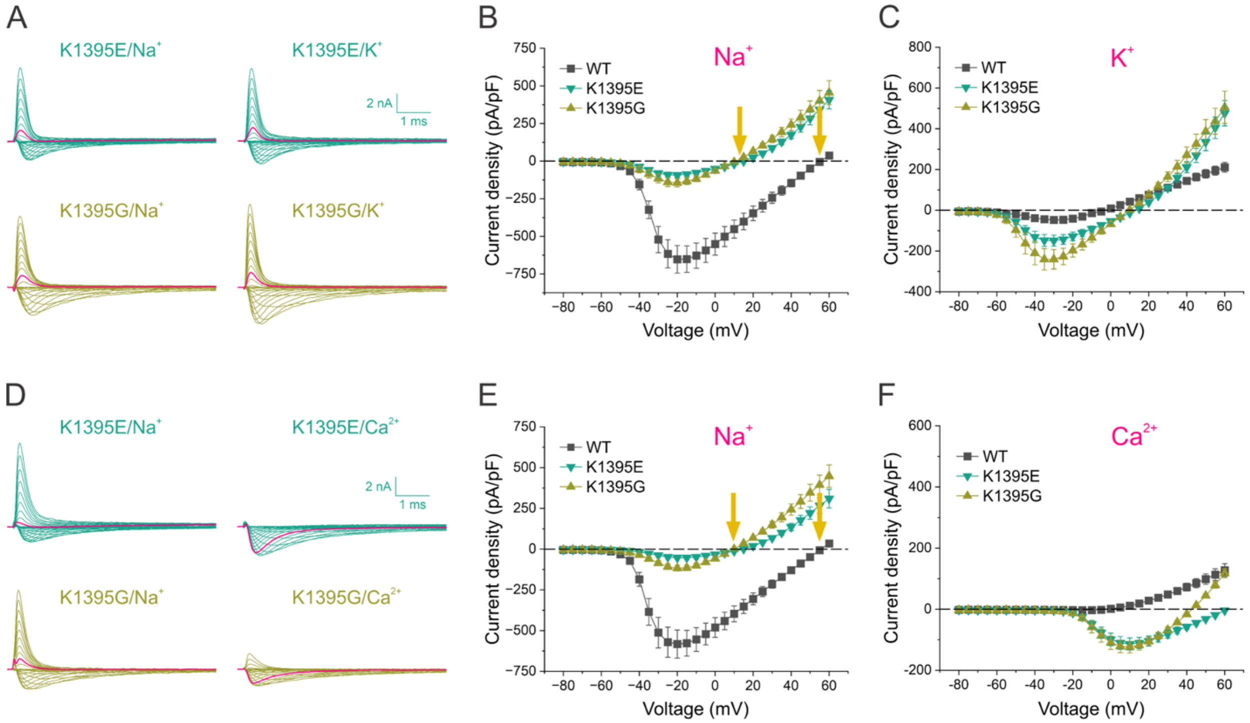


**Supplemental Figure 1. Ion selectivity and gating properties of $Na_V1.7$ K1395E and K1395G channels transiently expressed in HEK293 cells. A)** Representative traces from cells expressing K1395E (teal) or K1395G (olive) channels in NaCl-bath and corresponding recordings in KCl-bath from the same cell, with currents evoked by stimuli at +20 mV being highlighted (pink traces). **B** and **C)** The current density-voltage relationships of K1395E (teal) and K1395G (olive) channels in NaCl-bath **(B)** and KCl-bath **(C)**, with corresponding curves of WT channels (black, the same data shown in Fig 2B and 2C) being included for comparison. A reference line (dashed black line) at 0 mV was added to delineate the reversal potential ($V_{rev}$) for each channel. In NaCl-bath **(B)**, the maximal current densities of K1395E and K1395G channels were significantly smaller than that of WT channel, the $V_{rev}$ of both mutants were hyperpolarized when compared to WT channel (highlighted by golden arrows). In KCl-bath **(C)**, although both mutants produced large inward currents, only K1395G reached statistical significance when compared to WT channel. **D)** Representative traces from cells expressing K1395E (teal) or K1395G (olive) channels in NaCl-bath and corresponding recordings in $CaCl_2$-bath from the same cell, with currents evoked by stimuli at +20 mV being highlighted (pink traces). The same scale bar is applied for all four recordings. **E** and **F)** The current density-voltage relationships of K1395E (teal) and K1395G (olive) channels in NaCl-bath **(E)** and CaCl2-bath **(F)**, with corresponding curves of WT channels (black, the same curve shown in Fig. 2E and 2F) being included for comparison. A reference line (dashed black line) at 0 mV was added to delineate the reversal potential ($V_{rev}$). In $CaCl_2$-bath **(F)**, both K1395E and K1395G produced inward currents, suggesting a permeability to $Ca^{2+}$. The $V_{rev}$ of K1395E is more depolarized in $CaCl_2$-bath when compared to that of K1395G channel, indicating a higher permeability to $Ca^{2+}$. Data were presented as mean ± SE.

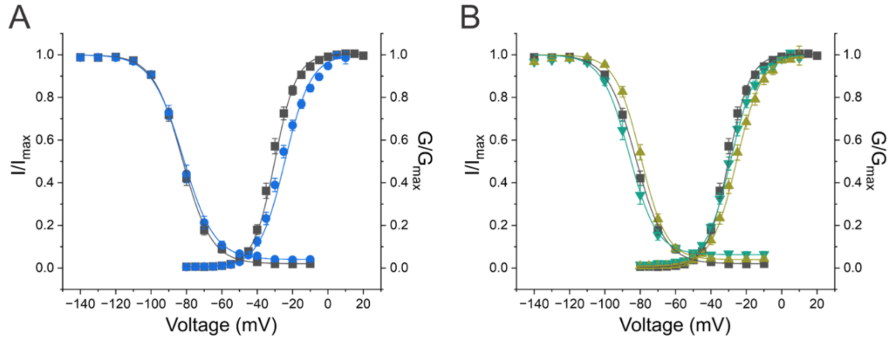


**Supplementary Figure 2. Gating properties of $Na_V1.7$ wildtype and K1395 mutant channels transiently expressed in HEK 293 cells. A)** The activation and steady-state fast inactivation curves of WT (black) and K1395R (blue) channels. There was a small, depolarizing shift in activation curve of K1395R, when compared to WT channel. The steady-state fast inactivation was not different between two channels. **B)** The activation and steady-state fast inactivation curves of K1395E (teal) and K1395G (olive) channels, with corresponding curves of WT channels (black, the same curves shown in Supplemental Fig 2A) being included for comparison. There was a small but statistically significant depolarizing shift in activation curve of K1395G, when compared to WT channel. The steady-state fast inactivation of both mutants was not different to that of WT channel, though the $V_{1/2,fast}$ of K1395E was significantly more hyperpolarized when compared that of K1395G channel. Data were presented as mean ± SE.

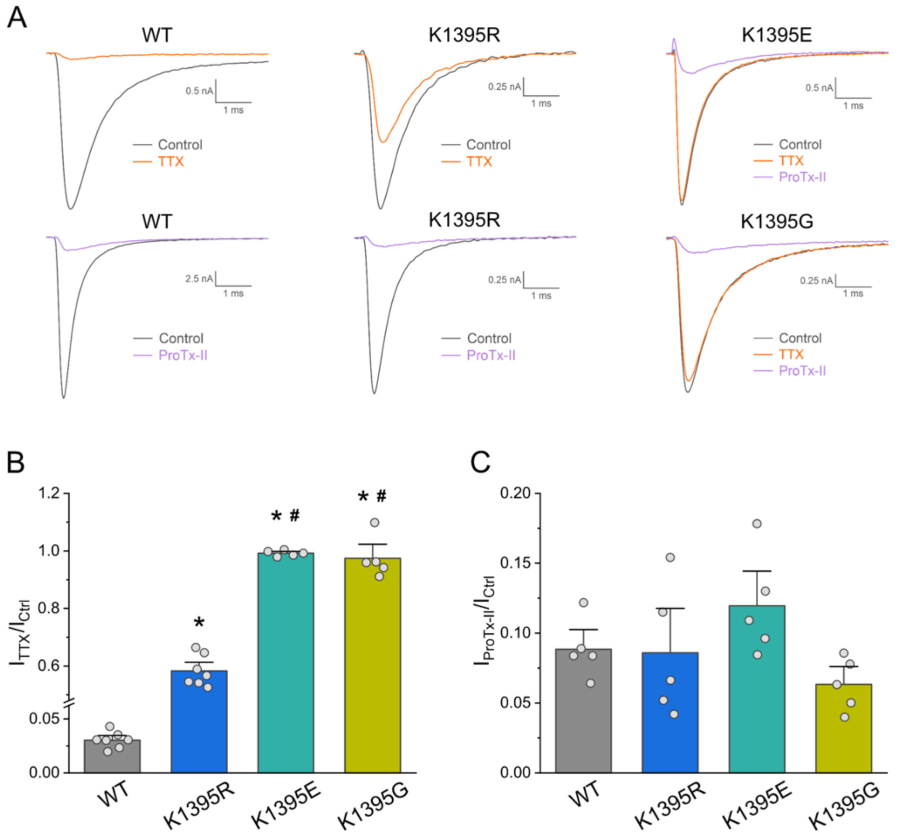

**Supplementary Figure 3. Pharmacological responses of $Na_V1.7$ WT channel and K1395 mutant channels to sodium channel blockers in HEK 293 cells. A)** Representative currents of WT, K1395R, K1395E and K1395G channels before and after application of TTX (1 μM) and ProTx-II (10 nM). The effects of TTX and ProTx-II on WT and K1395R channels were investigated in different cells because the two channels are sensitive to 1 μM TTX, whereas the effects of the toxins on K1395E and K1395G were measured sequentially on the same cell (first TTX, followed by superfusion of ProTx-II) because these channels are resistant to 1 μM TTX. **B)** The average responses of WT and K1395 mutants to TTX. TTX (1 μM) almost completely blocked WT currents, but only partially inhibited K1395R currents, and had little effect on K1395E and K1395G channels. **C)** The average residual currents of WT and K1395 mutants in the presence of ProTx-II (10 nM). ProTx-II caused a similar blockage on K1395 mutants as it did on WT channels, suggesting that K1395 mutants retains the sensitivity to ProTx-II. Data are presented as mean ± SE, * indicates $p < 0.05$ vs WT, and # indicates $p < 0.05$ vs K1395R by one way ANOVA.

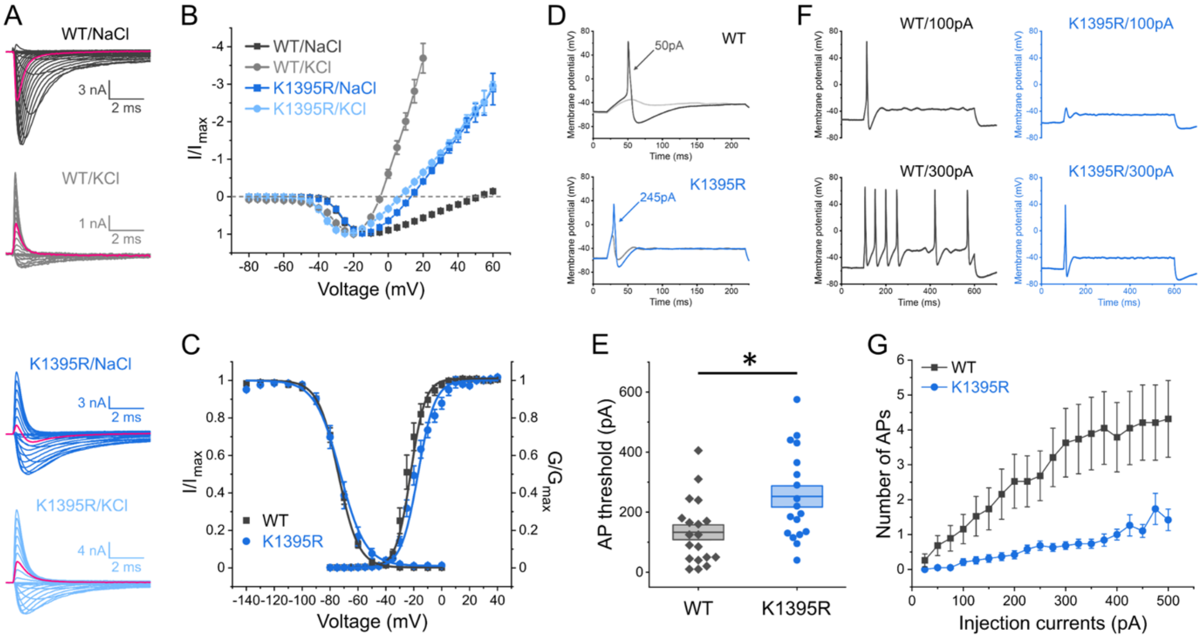


**Supplementary Figure 4. Expression of K1395R shifted reversal potentials of adult rat DRG neurons and reduced neuronal excitability. A-C)** Voltage-clamp recordings**. A)** Representative currents recorded in NaCl- and KCl-bath from DRG neurons expressing human Nav1.7 WT or K1395R channels, with currents evoked by stimuli at +20 mV being highlighted (pink traces). **B)** The current-voltage (IV) relationships of WT and K1395R channels expressed in HEK 293 cells. A reference line (dashed black line) at 0 mV was added to delineate the reverse potential for each curve. K1395R channels exhibit a hyperpolarized reverse potential and large outward currents in NaCl-based extracellular solution and produce large inward potassium currents in KCl-based extracellular solution, demonstrating an elevated permeability to $K^+$. **C)** The activation and steady-state fast inactivation curves of WT (dark grey) and K1395R (blue) channels. K1395R substitution shifted the $V_{1/2}$ of activation curve by +7.1 mV, with no effect on fast inactivation. **D-G)** Current-clamp recordings. For current-clamp experiment, adult rat DRG neurons transfected with Nav1.7 WT or K1395R constructs were pretreated with inflammatory mediators (37℃ for 4 hrs) before current-clamp recording. **D)** The representative APs evoked by 200-ms sustained stimuli in DRG neurons transfected with WT (top panel) or K1395R channels (bottom panel). Higher injecting currents are required to evoke APs in cells expressing K1395R channel, accompanying with lower peak amplitude of APs. **E)** The individual and average current thresholds of DRG neurons expressing WT (dark grey) or K1395R (blue) channels. K1395R significantly increased current threshold of AP in adult rat DRG neurons. Data are presented as mean ± SE, * indicates $p < 0.05$, K1395R vs WT by two-sample *t* test. **F)** The representative traces of APs elicited by sustained 500-ms current injections (100 and 300 pA) in an individual DRG neuron expressing WT (left panels) or K1395R (right panels) channels at resting membrane potential (RMP). The 300-pA stimulus evoked multiple APs in the cell expressing WT channel, but not in the cell expressing K1395R channel. **G)** The mean firing frequency of DRG neurons expressing WT and K1395R channels in response to a series of sustained current injections ranging from 25 to 500 pA with 25-pA increments at RMP. DRG neurons expressing WT channels tend to fire multiple APs after the IM treatment, while neurons expressing K1395R produced less APs when compared to neurons expressing WT channels. Statistical analysis on firing frequency was performed based on area under the curve (AUC), cells expressing WT channels fired more APs while compared with cells expressing K1395R mutant. Data are presented as mean ± SE, * indicates $p < 0.05$, K1395R vs WT by Mann-Whitney test.

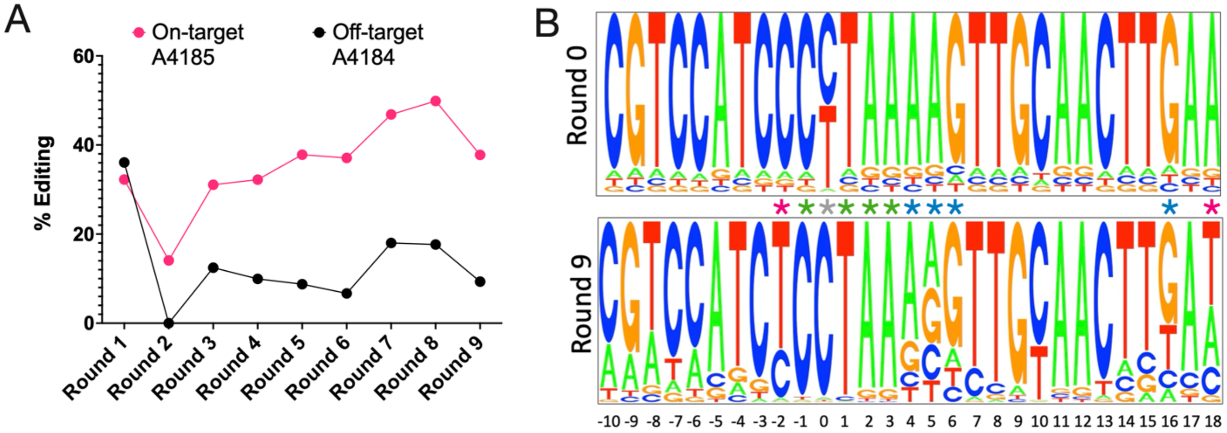


C

| Guide | Sequence | Reads | # Mismatches |
| --- | --- | --- | --- |
| g1 | AGACAATCTCCTAAAAGTTGTAACTTGAT | 4997 | 6 |
| g2 | CGTCCATCTCCTAAGGTTTGCAACTGTAA | 1188 | 6 |
| g3 | AGACAATCTCCTAAAGGTTGTAACTTGAT | 1145 | 7 |
| g4 | CATTCCTCCCCTAAACGTTGCAACTTGAT | 670 | 5 |
| g5 | AGACAATCTCCTAAAAGTCGTAACTTGAT | 550 | 7 |
| g6 | AGACAATCTCCTAAAAGTTGTAACTCGAT | 454 | 7 |
| g7 | CATCCATCTCCTAAACATTGCAACGTTAA | 407 | 6 |
| g8 | AGACAATCTCCTAAAAGTTGTAATTTGAT | 377 | 7 |
| g9 | AGACAATCTCCTAAAAGTTGTAACTTAAT | 370 | 7 |
| g10 | AGACAATCTCCTAAAAGCTGTAACTTGAT | 253 | 7 |
| g11 | AGACAATCTCCTAAACGTTGTAACTTGAT | 237 | 7 |
| g12 | AGACAATCTCCTAAAAGTTGTAACTTGGT | 215 | 7 |
| g13 | TGAGAATCCCCTAACTGTTTCAACTAGAT | 209 | 9 |
| g14 | CGTCCATCTCCTAAGGTTTACAACTGTAA | 201 | 7 |
| g15 | AGATAATCTCCTAAAAGTTGTAACTTGAT | 198 | 7 |
| g16 | AGACAATCTCCTAAAACTTGTAACTTGAT | 198 | 7 |
| g17 | AGACAATCTCCTAAAAGTTGTAACCTGAT | 198 | 7 |
| g18 | AGACAATCTCCTAAATGTTGTAACTTGAT | 172 | 7 |
| g19 | CGTCCAGCTCCTAAAAGTTGCAACTCGAC | 172 | 4 |
| g20 | AGACAATCTCCTAAAAATTGTAACTTGAT | 170 | 7 |
| g21 | AGACAATCTCCTAAAAGTTGTAACATGAT | 165 | 7 |
| g22 | AGACCATCCCCTAACCGTTGCAACTTGAT | 165 | 5 |
| g23 | CGTCCATCTCCTAGGGTTTGCAACTGTAA | 159 | 7 |
| g24 | AGACGATCTCCTAAAAGTTGTAACTTGAT | 153 | 6 |
| g25 | AGACAATCTCCTAAACGTTGTAACTCGAT | 147 | 8 |

| Guide | Sequence | Reads | # Mismatches |
| --- | --- | --- | --- |
| g26 | AGACAATCTCCTAAAGGTTGTAACATGAT | 136 | 8 |
| g27 | AGACAATCTCCTAAAAGTTGCAACTTGAT | 133 | 5 |
| g28 | CATACGGCCCCTAAAGGTTGCAACCTGAT | 132 | 7 |
| g29 | AGACCATCCCCTAAACACTGCAACTTGAT | 131 | 6 |
| g30 | CGTCCATCTCCTAAGGTTTGTAACTGTAA | 131 | 7 |
| g31 | CGTCCAGCTCCTAAAGGTTGCAACTCGAC | 120 | 5 |
| g32 | AGACAGTCTCCTAAAAGTTGTAACTTGAT | 117 | 7 |
| g33 | CATTCCTCCCCTAAACGTTGCAACCTGAT | 113 | 6 |
| g34 | CGTCCATCTCCTAAGGTTTGCAACTGTAT | 106 | 7 |
| g35 | AGACAATCTCCTAAAAGTTGTAGCTTGAT | 104 | 7 |
| g36 | AGACAATCTCCTAAAAGCTGTAACATGAT | 103 | 8 |
| g37 | CATTCCTCCCCTAAACGTTGTAACTTGAT | 99 | 6 |
| g38 | CGTCAAACCCCTAACTGTTGCAACTTGCT | 99 | 6 |
| g39 | AGACAATCTCCTAGAAGTTGTAACTTGAT | 96 | 7 |
| g40 | AGACAATCTCCTAAAAGTCGTAATTTGAT | 88 | 8 |
| g41 | AGGTCCATCTCCTAAACTTGTAAATTGCA | 87 | 13 |
| g42 | CGTCCATCTCCTAAGGTCTGCAACTGTAA | 86 | 7 |
| g43 | AAACAATCTCCTAAAAGTTGTAACTTGAT | 85 | 7 |
| g44 | AGACAATCTCCTAAAGGTTGTAACTTAAT | 83 | 8 |
| g45 | AGACAATCTCCTAAAGGTTGTAACTTAGT | 79 | 9 |
| g46 | AGACAATCTCCTAAAAGTTGTAATTCGAT | 76 | 8 |
| g47 | AGACAATCTCCTAAAGGTTGTAACTCGAT | 76 | 8 |
| g48 | AGACAATCTCCTGAAAGTTGTAACTTGAT | 76 | 7 |
| g49 | GGACAATCTCCTAAAAGTTGTAACTTGAT | 74 | 6 |
| g50 | CATCCATCTCCTAAGGTTTGCAACTGTAA | 74 | 7 |

**Supplemental Figure 5. Selection assay analysis. A)** Changes in *in vitro* editing percentages of the overall RNA hairpin pool during selection assay. Hairpin pools were incubated with 2-0.015 µg of protein extract of HEK-293 cells overexpressing 4λNDD. The graph shows the results for 0.25 µg of protein extract. **B)** Logo plots showing the change in base preference at each position of the gRNA from the original template to the one obtained after 9 rounds of the selection assay. A gray asterisk denotes the C mismatch opposite to the target A, green asterisks show example positions that preferred the original base, while red asterisk show example positions that completely changed base preference and blue show example positions without a strong base preference. **C)** List of the 50 topmost enriched guides at the end of round 9 of the selection assay. The list shows the number of individual reads for each sequence and the number of mismatches in comparison to the perfectly complementary guide. Letters in red in the sequence denote the mismatched positions.

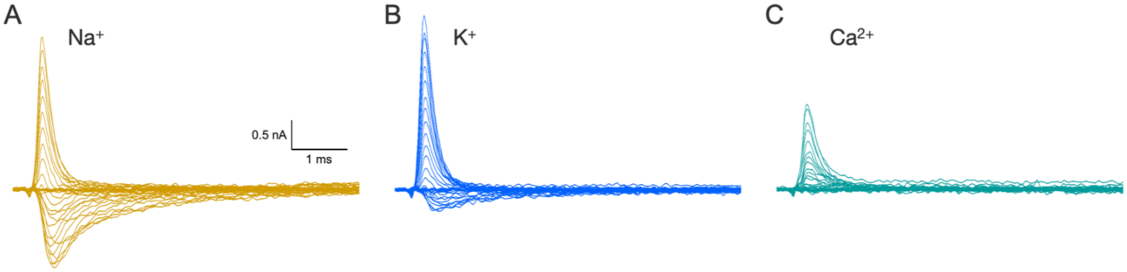


**Supplemental Figure 6. Representative recordings of a Sus h1.7s-WT cell transfected with g23-4λNDD-WT in NaCl-, KCl-, and $CaCl_2$-bath using Qube 384 automated patch-clamp system.** Large outward currents in NaCl-bath **(A)** indicate the expression of edited channels. There are no apparent inward currents in $CaCl_2$-bath **(C)**, suggesting little or no expression of K1395G or K1395E channels. The scale bar in A is applied for all three traces.

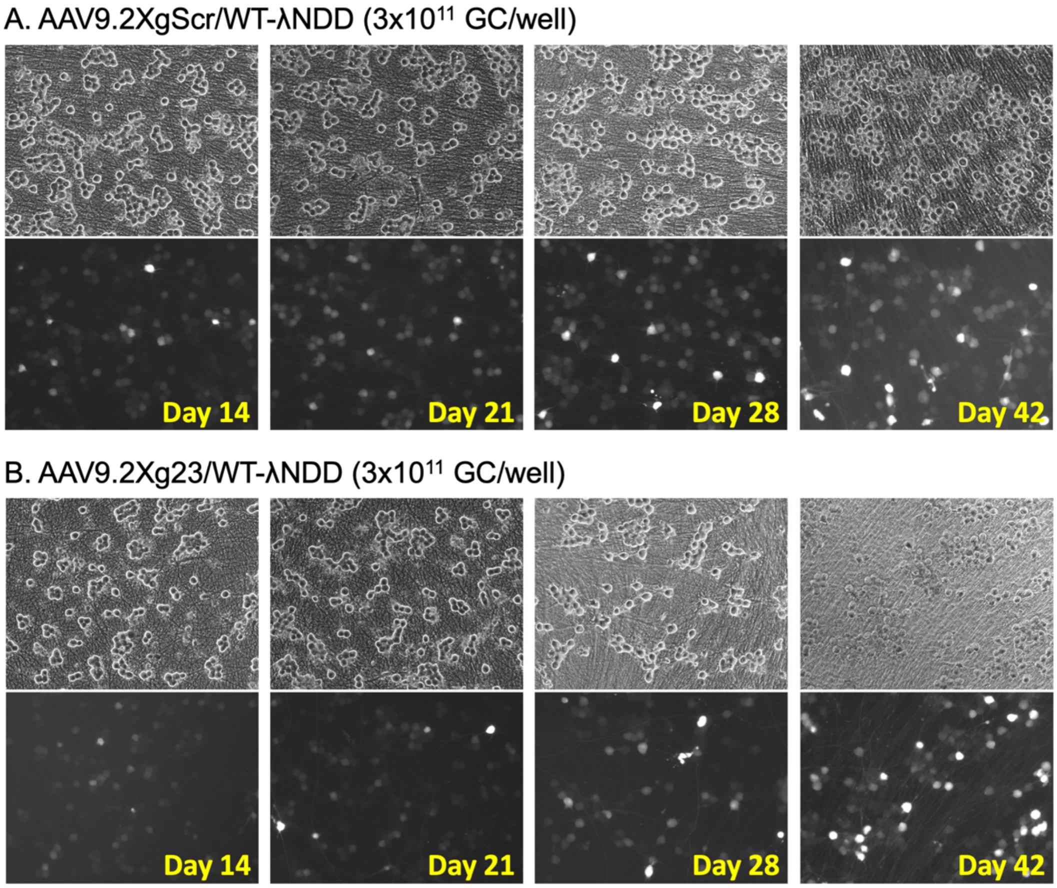


**Supplemental Figure 7. Time-dependent increase in expression of SDRE in human iPSC-SNs.** Sensory neurons differentiated from human iPSC clone 300 were infected with inactive gScr-4λNDD-WT **(A)** and g23-4λNDD-WT **(B)** SDRE, images of bright field and green fluorescence on Day 14, 21, 28, and 42 post infection are shown. Both SDRE reagents produced time-dependent enhancement of GFP signals, suggesting increased expression of the editing cassettes with time post infection.

**Supplemental Table 1. The biophysical of Nav1.7Sns WT and K1395R channels expressed in adult rat DRG neurons.**

| | **$V_{rev}$ (mV)** | | **Activation in NaCl-Bath** | | | **Inward current density (pA/pF)** | |
|---|---|---|---|---|---|---|---|
| | In NaCl-Bath | In KCl-Bath | **$V_{1/2,act}$ (mV)** | **dV** | **n** | **$I_{Na}$** | **$I_K$** |
| **WT** | 51.9 ± 1.4 (7) | -3.9 ± 0.3 (7) | -24.1 ± 1.9 | 4.79 ± 0.59 | 6 | -999 ± 201 (6) | -69 ± 20 (7) |
| **K1395R** | 13.1 ± 0.9 (9)* | 6.8 ± 0.1 (6)* | -17.6 ± 1.6 | 7.52 ± 0.46* | 8 | -395 ± 57 (8)* | -528 ± 122 (6) |
| **K1395R-low**[a] | 28.0 ± 3.0 (4)* | 6.2 ± 0.6 (4)* | -12.9 ± 4.3* | 8.72 ± 0.63* | 4 | -250 ± 88 (4)* | -117 ± 42 (4) |

* $p < 0.05$ K1395R vs WT, One-Way ANOVA followed by *Tukey* test.

[a] Data of K1395R-low show relatively depolarized reverse potentials in NaCl-Bath, probably due to the relatively lower expression ratio of K1395R in the presence of endogenous sodium channels including Nav1.6, Nav1.7, Nav1.8, and Nav1.9 channels.

**Supplemental Table 2. Summary of current clamp data on rat DRG neurons transiently transfected with Nav1.7Sns WT or K1395R expression vectors.**

| | n | RMP (mV) | AP evoked by 200-ms stimuli | AP evoked by 2-ms stimuli | |
|---|---|---|---|---|---|
| | | | Threshold (pA) | Threshold (pA) | AP peak (mV) |
| **WT** | 19 | -60.4 ± 2.0 | 133 ± 25 | 373 ± 39 | 58.0 ± 2.4 |
| **K1395R** | 18 | -60.0 ± 1.3 | 252 ± 35* | 461 ± 50 | 33.5 ± 4.0[†] |

* $p<0.05$, K1395R vs WT by two sample t test for Threshold/200ms; [†] $p<0.05$, K1395R vs WT by Mann-Whitney test for AP peak.

**Supplemental Table 3. Oligonucleotides used for the selection assay and editing evaluation.**

| Oligo Name Name | Sequence |
| --- | --- |
| Target Oligo | ACTCCGATGGCTGCAGTCCCTAATACGACTCACTATAGGGTGGTTGCCATAAGCGGATCATCGGGAGGAGAAACGGGTACCTATCTCTGCTTCAAGTTGCAACTTTTAAGGGATGGACGATTATTATGTATGGGGAGGGAAAACAATATAGAGTGAG |
| Guide Oligo | CTATCTACCTATCTCGGCCCTTTTTCAGGGCC(N4:03030391)(N4)(N2:03910303)(N1:91030303)(N1)(N3:03039103)(N4)(N4)(N3)(N2)(N1)(N1)(N2)(N4)(N4)(N4)(N4)(N1)R(N3)(N3)(N3)(N1)(N4)(N3)(N3)(N1)(N2)(N3)GGCCCTTTTTCAGGGCCATTATGTATGCTCACTCTATAT |
| Universal forward primer | TGGTTGCCATAAGCGGATCATCGGGAGGAGAAACGGG |
| Universal reverse primer | TTTGGTTGGACTGGGTTTGGAACGCTCGCCTCGCTATC |
| Synthesis forward primer | ACTCCGATGGCTGCAGTCCCTAATACGACTCACTATAGGG |
| Synthesis reverse primer | TTTGGTTGGACTGGGTTTGGAACGCTCGCCTCGCTATCTACCTATCTC |
| hNav_ARMS_PCR_-1C_fwd | ACCTATCTCTGCTTCAAGTTGCAACTTTTCG |
| hNav_Reg_fwd | ATGTATGGGGAGGGAAAACAATATAGAGTGAG |
| hNav1.7_2.5kb_rev primer | AAGGTGGAGAGGTGGTGGATG |
| hNav1.7_Target_K_fwd | ACGGTTTCCTGCAAGTCAAGTTCC |
| hNav1.7_Target_K_rev | ATCACTCGGAACAGGGTAGGGGAC |
| hNav1.7_Target_K_nested_fwd | AGTCAAAATGTGCGATGGAAAAACC |
| hNav1.7_Target_K_nested_rev | TTGTCACTAGGTCAAATATACATCC |
| hNav1.7_seq_rev | AATTGGCTTTTGTGGCTTCTTGG |
